# Aging Reshapes Brain Variability Gradients and Their Cognitive-Health Implications in 36,861 Adults

**DOI:** 10.64898/2026.12.18.775136

**Authors:** Zeyu Cheng, Jie Zhang, Zhaowen Liu, Zhengxu Lian, Songjun Peng, Ruohan Zhang, Nanyu Kuang, Yu Liu, Jianfeng Feng, Xinran Wu

**Affiliations:** Institute of Science and Technology for Brain-Inspired Intelligence, Fudan University, Shanghai, 200433, PR China; Key Laboratory of Computational Neuroscience and Brain Inspired Intelligence, Fudan University, Ministry of Education, PR China; School of Computer Science, Northwestern Polytechnical University, Xi’an, PR China; Shanghai Jiao Tong University School of Medicine, Shanghai, PR China; Warwick Manufacturing Group (WMG), University of Warwick, Coventry, CV4 7AL, UK; Neuroimaging Research Branch, National Institute on Drug Abuse, National Institutes of Health, Baltimore, Maryland, USA; Department of Physics, Hong Kong Baptist University, Hong Kong SAR of China; Shanghai Center for Mathematical Sciences, Shanghai, 200433, PR China; Department of Computer Science, University of Warwick, Coventry, CV4 7AL, UK; Collaborative Innovation Center for Brain Science, Fudan University, Shanghai, 200433, PR China; Fudan ISTBI-ZJNU Algorithm Centre for Brain-inspired Intelligence, Zhejiang Normal University, Jinhua, PR China; School of Psychology, Shanghai Jiao Tong University, Shanghai, 200030, PR China

**Author notes:** Correspondence should be addressed to Jie Zhang or Xinran Wu. These authors contributed equally to this work (Zeyu Cheng, Jie Zhang, Zhaowen Liu).

## Abstract

The brain’s capacity to flexibly adapt to environmental demands is critical for survival but is highly susceptible to aging. Here, we analyzed resting-state fMRI data from 36,861 participants aged 44–82 years from the UK Biobank to characterize age-related changes in brain connectivity variability using time-varying functional connectivity analysis. We identified two distinct aging-related patterns: increased sensorimotor connectivity fluctuations (Vpos, positively correlated with age) and decreased frontoparietal flexibility (Vneg, negatively correlated with age). Vpos was associated with cortical atrophy, inflammation, fatigue, depression and physical illnesses. In contrast, higher Vneg was linked to better cognitive performance, higher frontoparietal myelination, and a healthier physiological state, suggesting preserved frontoparietal flexibility as a hallmark of successful aging. Genome-wide association and plasma proteomic analyses implicated an intergenic chromosome 2q14.1 locus near PAX8 (rs62158168, P = 2.14 × 10^-11^) and circulating prokineticin 1 (PROK1, P = 4.35 × 10^-6^) in Vpos. In prospective survival analyses (median follow-up 4.34 years), higher Vpos predicted incident anxiety disorders (ICD-10 F41; hazard ratio = 1.32, P = 8 × 10^-6^), whereas exploratory lifestyle mediation effects were evident cross-sectionally at imaging assessment. These findings uncover distinct trajectories of low- and high-order network connectivity variability during aging and suggest that imbalanced connectivity variability may underlie cognitive decline and mental health disorders.

## Introduction

With the intensification of population aging, cognitive impairment in older adults and its associated issues have garnered increasing attention. As the brain ages, it undergoes a series of structural and functional changes that contribute to cognitive decline and elevate the risk of neurodegenerative diseases and dementia (Livingston et al., 2024). Notably, there is considerable inter-individual variability in brain aging. Some individuals exhibit significant cognitive deterioration and pathological changes as early as middle age, whereas others maintain relatively intact cognitive functions well into old age (Deary, Weiss, & Batty, 2010; Mendez, 2017; Wyss-Coray, 2016). These individual differences in brain health exert profound impacts on individuals, families, and society as a whole (Wasay, Grisold, Carroll, & Shakir, 2016).

Among the many features of brain aging, alterations in brain network plasticity may represent a key factor influencing cognitive health in later life. The human brain is organized into multiple functional networks that interact to support higher-order cognitive processes. Functional brain networks derived from functional magnetic resonance imaging (fMRI) have proven valuable for understanding the large-scale organization of the brain (Bullmore & Sporns, 2009). In these networks, nodes correspond to macroscopic brain regions, while edges represent the correlations between brain activities, commonly referred to as functional connectivity (FC).

Recent studies have revealed that the brain operates as a dynamic and complex network system, capable of flexibly adjusting its connectivity patterns to meet changing internal and external demands (Preti, Bolton, & Van De Ville, 2016). These dynamic properties are crucial for supporting advanced cognitive functions. However, how these dynamic features change during brain aging, and the factors that modulate them, remain largely unknown. Some studies have reported that older adults exhibit reduced dynamic flexibility in higher-order cognitive networks (such as the frontoparietal network), alongside increased fluctuations in lower-order networks (such as the sensorimotor network), which may contribute to cognitive decline (Battaglia et al., 2020; Cabral, Kringelbach, & Deco, 2017). Moreover, aberrant network dynamics have been implicated in neuropsychiatric and mental health conditions (Damaraju et al., 2014). Although lifestyle interventions such as physical exercise have been linked to preserved functional brain network plasticity in older adults (Voss et al., 2010), research on dynamic brain networks in aging remains limited. Nonetheless, significant limitations persist in the current literature. Most studies are based on small sample sizes, resulting in limited statistical power. Additionally, these studies often focus solely on global network dynamics without detailed analysis of changes in inter-regional connectivity patterns. Furthermore, the molecular and biological mechanisms underlying dynamic network changes, as well as their potential determinants (such as genetic, environmental, or lifestyle factors), remain poorly understood.

Here, we conducted a comprehensive analysis of time-varying variability in functional connectivity, extracted from multi-center brain MRI scans of 40,223 participants in the UK Biobank. To characterize the specific variability of nodal connectivity patterns, we employed the network connectivity variability metric proposed by Zhang et al., which quantifies the short-term dynamic changes in regional and whole-brain connectivity patterns. This metric is considered a proxy for network plasticity and has been linked to higher-order cognitive abilities such as intelligence and creativity. Here, leveraging resting-state fMRI from 36,861 UK Biobank adults (selected from 40,223 scanned participants after head-motion quality control), we addressed three progressive questions: (1) how regional FC temporal variability reorganizes along the cortical hierarchy during aging and which neurobiological and structural substrates underlie this shift; (2) how age-divergent variability components relate to behavioral phenomes, systemic blood biomarkers, plasma proteomics, and common genetic variation; and (3) whether modifiable lifestyle factors statistically mediate these links and whether FC variability prospectively predicts incident clinical disorders (Fig. 1).

**Figure 1:**
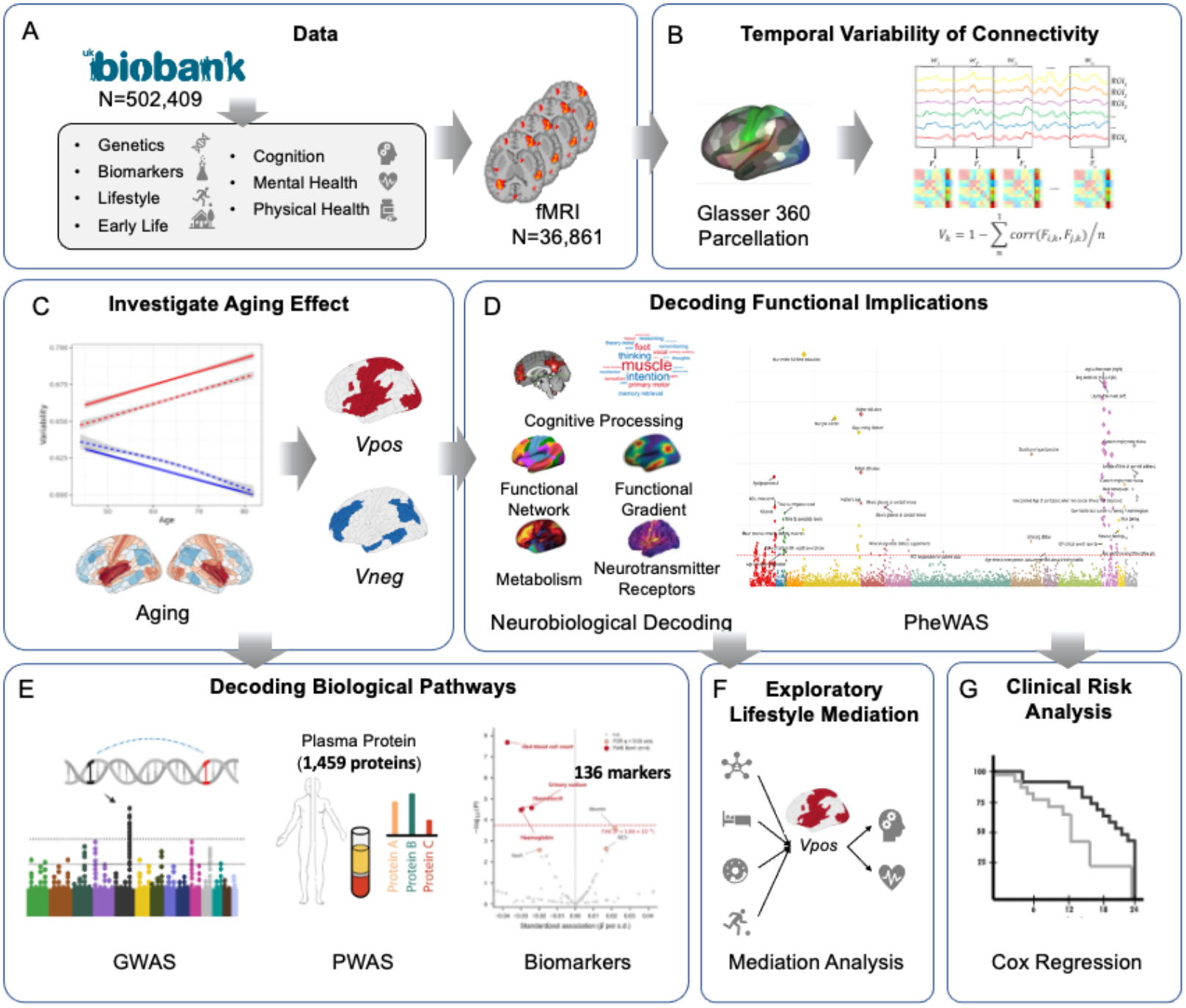
Study design and analytical workflow. a, Multimodal UK Biobank cohort (N = 502,409 across genetics, biomarkers, lifestyle, early-life, cognitive, mental health, and physical health domains; resting-state fMRI analytic sample N = 36,861 after excluding 3,362 participants with mean framewise displacement > 0.2 mm). b, Regional functional connectivity (FC) temporal variability computed across non-overlapping time windows (averaged across 20, 30, 40, and 50 TRs) on the Glasser 360 cortical parcellation. c, Linear mixed-effects age modeling separating Bonferroni-significant age-increasing (Vpos, 193 parcels) and age-decreasing (Vneg, 75 parcels) cortical regions. d, Decoding functional implications through multi-scale neurobiological decoding (Neurosynth cognitive processing, Yeo-7 functional networks, principal functional gradient, cortical metabolism, and neurotransmitter receptors/transporters via neuromaps) alongside phenome-wide behavioral and clinical association scanning (PheWAS). e, Decoding biological pathways via genome-wide association studies (GWAS), Olink plasma proteome-wide association analysis (PWAS; 1,459 plasma proteins), and targeted blood and metabolic biomarker analyses (136 markers), complemented by brain-wide structural and microstructural MRI associations. f, Exploratory lifestyle mediation testing whether Vpos and Vneg statistically mediate associations between baseline lifestyle factors and cognitive or mental health outcomes. g, Clinical risk analysis using prospective Cox proportional hazards regression to evaluate whether Vpos and Vneg predict incident ICD-10 diagnoses over follow-up.

## Results

### Baseline topography and divergent age-related trajectories of FC variability

UK Biobank provided data from 36,861 UK adults (brain data collected at Instance 2; ages 44–82 years; 16,826 men). Regionally averaged BOLD timeseries for Glasser 360 parcellation atlases were used to calculate functional connectivity variability. Based on the previous paper by Zhang et al. (J. Zhang et al., 2016), we calculated the functional connectivity variability, which calculates the inter-window dissimilarity between the functional connectivity patterns of each brain region and all other brain regions in the whole brain in multiple non-overlapping time windows, to quantify the level of flexible change in the connectivity patterns of each brain region. Group-averaged variability was highest in occipital, parietal, and limbic cortices and lowest in lateral frontal and temporal cortices (Fig. 2a; Supplementary Table S1), consistent with prior observations (J. Zhang et al., 2016).

**Figure 2:**
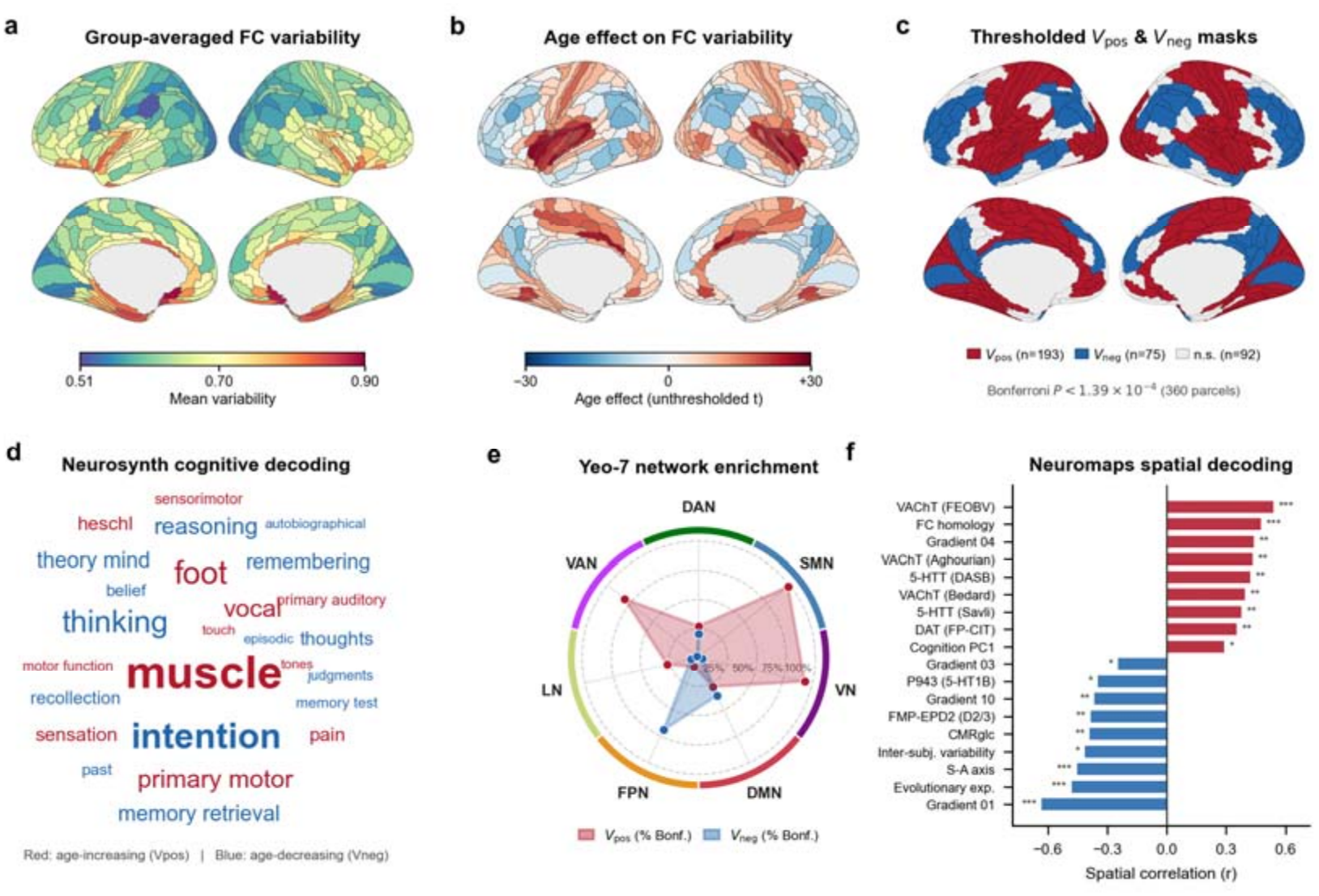
Spatial topography, bidirectional aging maps, and neurobiological decoding of FC variability. a, Group-averaged cortical distribution of regional FC variability across the Glasser 360 parcellation (n = 36,861 UK Biobank participants at Instance 2; range 0.51–0.90). b, Unthresholded cortical age effects (t-statistic) from linear mixed-effects models adjusting for sex, race, mean framewise displacement, SNR, total intracranial volume, and assessment centre (n = 35,367; Supplementary Table S3). c, Bonferroni-thresholded composite masks (P < 1.39 × 10^-4^ across 360 parcels) defining age-increasing Vpos (red, n = 193 parcels), age-decreasing Vneg (blue, n = 75 parcels), and non-significant parcels (light grey, n = 92). d, Neurosynth meta-analytic cognitive decoding of the aging variability t-map (|r| > 0.35, P < 10^-5^; red, age-increasing Vpos; blue, age-decreasing Vneg). e, Within-network proportion of Bonferroni-significant age-increasing (red, Vpos) and age-decreasing (blue, Vneg) parcels across the seven Yeo functional networks. f, Spatial correlations between the aging variability t-map and 18 spin-significant neuromaps cortical annotations (two-sided spin permutation tests, 10,000 rotations; *P_spin < 0.05, **P_spin < 0.01, ***P_spin < 0.001; Supplementary Table S5).

In the age-association analysis, we found a trend: the variability of aging between the sensorimotor cortex and the associative cortex was reversed, and the variability of lower brain regions dominated by sensorimotor regions, auditory regions and visual networks increased with age, while the variability of higher brain regions dominated by frontoparietal network (FPN) and default mode network (DMN) decreased with age. According to the 7 network arrangement of Yeo et al (Yeo et al., 2011), we estimated developmental trajectory of the average variability of the 7 networks and found progressive age-related increases in the somatomotor (SMN) and visual (VN) networks alongside steady declines in the FPN and DMN (193 age-increasing Vpos parcels and 75 age-decreasing Vneg parcels surviving Bonferroni correction; Fig. 2b,c,e; Supplementary Fig. S6; Supplementary Table S3).

Spatial decoding using neuromaps (10,000 spin permutations; Fig. 2f; Supplementary Table S5) revealed that the cortical aging map of FC variability aligned inversely with the principal functional gradient (Margulies et al., 2016) (r = −0.63, P_spin = 2.0 × 10^-4^), evolutionary cortical expansion (Hill et al., 2010) (r = −0.48, P_spin = 1.0 × 10^-4^), the sensorimotor–association (S–A) axis (Sydnor et al., 2021) (r = −0.45, P_spin = 2.0 × 10^-4^), inter-subject FC variability (Mueller et al., 2013) (r = −0.41, P_spin = 0.010), cerebral metabolic rate of glucose (CMRglc; r = −0.39, P_spin = 6.0 × 10^-3^), and cannabinoid type-1 receptor density (CB1R; r = −0.38, P_spin = 8.2 × 10^-3^). Conversely, age-increasing regions correlated positively with vesicular acetylcholine transporter density (VAChT; r = 0.54, P_spin = 2.0 × 10^-4^), cross-species FC homology (r = 0.48, P_spin = 9.0 × 10^-4^), serotonin transporter density (5-HTT; r = 0.42, P_spin = 1.4 × 10^-3^), and dopamine transporter density (DAT; r = 0.35, P_spin = 9.5 × 10^-3^). Neurosynth meta-analytic decoding (|r| > 0.35, P < 10^-5^; Fig. 2d) showed that age-increasing regions mapped onto motor execution, somatosensation, pain, and auditory processing, whereas age-decreasing regions mapped onto intention, reasoning, theory of mind, and episodic memory retrieval.

### Phenome-wide behavioral and clinical associations

We extracted the variability of brain regions that significantly increased with age (Vpos) and those that significantly decreased with age (Vneg) (p < 0.05, Bonferroni correction). Subsequently, we conducted a phenome-wide association study (PheWAS) across 7,888 non-imaging, non-assay PHESANT outcome variables spanning 11 phenotypic domains in the UK Biobank (excluding neuroimaging, procedural metrics, and blood or urine assays, which were evaluated separately in targeted biomarker models), adjusting for age at recruitment and at imaging, sex, assessment centre, mean framewise displacement and signal-to-noise ratio. The composite scores Vpos and Vneg were moderately correlated across participants (r = 0.48, P < 0.001). Applying Bonferroni correction across all 7,888 outcomes (P < 6.34 × 10^-6^) identified 237 significant associations for Vpos and 42 for Vneg (Fig. 3a–c; Supplementary Table S6).

**Figure 3:**
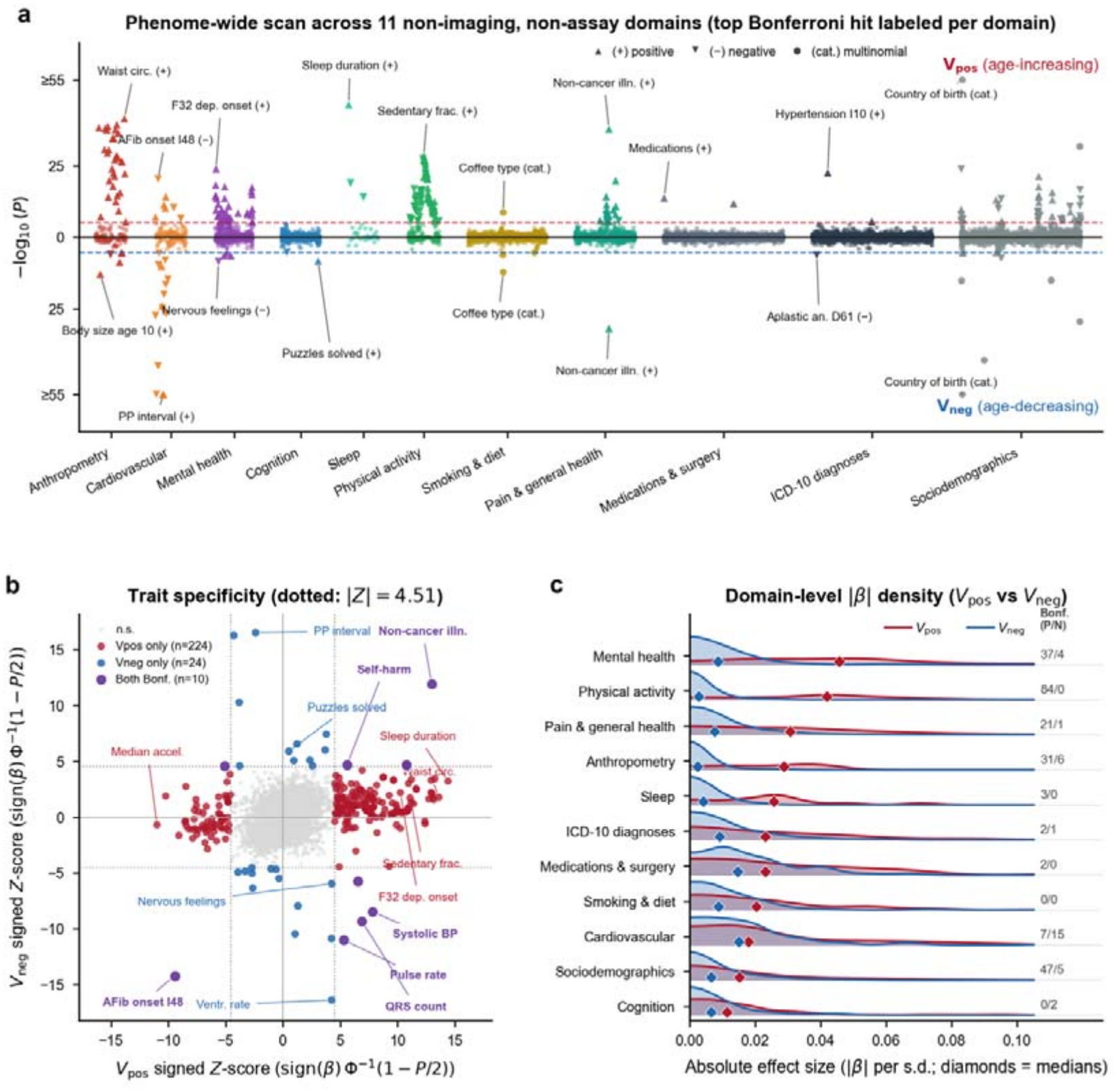
Phenome-wide specificity and domain-level associations of Vpos and Vneg across non-imaging, non-assay UK Biobank traits. a, Mirrored PheWAS Manhattan plot across 11 fine non-imaging, non-assay phenotypic domains (7,888 distinct PHESANT outcomes after excluding imaging, procedural metrics, and blood/urine assays; Vpos plotted upward, Vneg downward; dashed lines denote Bonferroni significance, P = 6.34 × 10^-6^; Supplementary Table S6). Marker shapes and label suffixes indicate association direction for Bonferroni-significant traits: upward triangles / (+), positive; downward triangles / (−), negative; circles / (cat.), unordered multinomial categorical. The top Bonferroni-significant hit is systematically labeled in every domain showing at least one significant association. b, Specificity and dissociation scatter plot using exact P-derived signed Z-scores (Z = sign(β) · Φ^-1^(1 − P/2); dotted box denotes the Bonferroni threshold |Z| = 4.51), separating numeric traits significant for Vpos only (red, n = 224), Vneg only (blue, n = 24), or both (purple, n = 10), with top non-redundant traits labeled in each class. c, Domain-level kernel density distributions of absolute standardized effect sizes (|β| per s.d., among well-powered traits with s.e. < 0.05) for Vpos (red) and Vneg (blue) across all 11 domains (diamonds denote domain medians; right-side column reports Bonferroni-significant trait counts for Vpos / Vneg). Abbreviations: AFib onset I48, date ICD-10 I48 (atrial fibrillation and flutter) first reported; Aplastic an. D61, date ICD-10 D61 (other aplastic anaemias) first reported; BP, blood pressure; F32 dep. onset, date ICD-10 F32 (depressive episode) first reported; Hypertension I10, date ICD-10 I10 (essential hypertension) first reported; Median accel., no-wear-time bias-adjusted acceleration median; Non-cancer illn., number of self-reported non-cancer illnesses; Sedentary frac., fraction of accelerometer wear time with acceleration ≤ 2 milli-gravities; Ventr. rate, ventricular rate; Waist circ., waist circumference.

Our findings revealed that Vpos was strongly associated with higher obesity-related indicators (such as body fat percentage and leg fat percentage), poorer economic conditions (unemployment), lower levels of physical activity (measured by accelerometer data), lower intelligence levels (reaction times), poorer mental health (seeking medical attention for anxiety, depression, or stress; seeking treatment for depression; substance abuse related to depression or anxiety), and worse general health indicators (number of medical visits). In contrast, Vneg showed strong associations with younger physical conditions (higher leg fat-free mass), higher intelligence levels, better economic conditions (employment and more stable living conditions), lower smoking and drinking rates, better mental health (less anxiety and impulsive behavior) and improved general health indicators.

#### Structural and microstructural brain substrates of FC variability

To determine the neuroanatomical substrates underlying the divergence between Vpos and Vneg, we next examined their associations with cortical morphometry, subcortical volume, and white matter microstructure. Across 547 Instance-2 image-derived phenotypes (n = 35,367; family-wise Bonferroni correction; Fig. 4a–d; Supplementary Table S7), 404 associations survived for Vpos and 232 for Vneg, revealing distinct rather than merely opposing structural profiles. Higher Vpos was broadly linked to global and regional gray matter atrophy—including smaller total cortical volume (β = −0.053, P = 1 × 10^-64^), thinner cortex (β = −0.066, P = 6 × 10^-34^), and reduced volumes across frontotemporal cortices and subcortical structures (brainstem, thalamus, hippocampus, amygdala, and putamen)—alongside elevated white matter hyperintensity (WMH) burden (β = +0.056, P = 1 × 10^-24^) and compromised white matter microstructure (lower mean fractional anisotropy, β = −0.027, P = 4 × 10^-7^, particularly in the thalamic radiations). In contrast, Vneg showed markedly fewer cortical morphometric associations and was preferentially coupled to white matter and myelin integrity: higher Vneg tracked lower total WMH volume (β = −0.034, P = 1.7 × 10^-10^), preserved tract microstructure (higher FA and intracellular volume fraction with lower mean diffusivity across association and projection tracts), and greater gray–white matter contrast—an imaging proxy of cortical myelination—across precentral, inferior parietal, supramarginal, pars opercularis, and middle/inferior temporal cortices. Together, these findings indicate that Vpos primarily indexes widespread cortical atrophy and vascular burden, whereas age-related declines in Vneg preferentially reflect white matter and cortical myelin degeneration.

**Figure 4:**
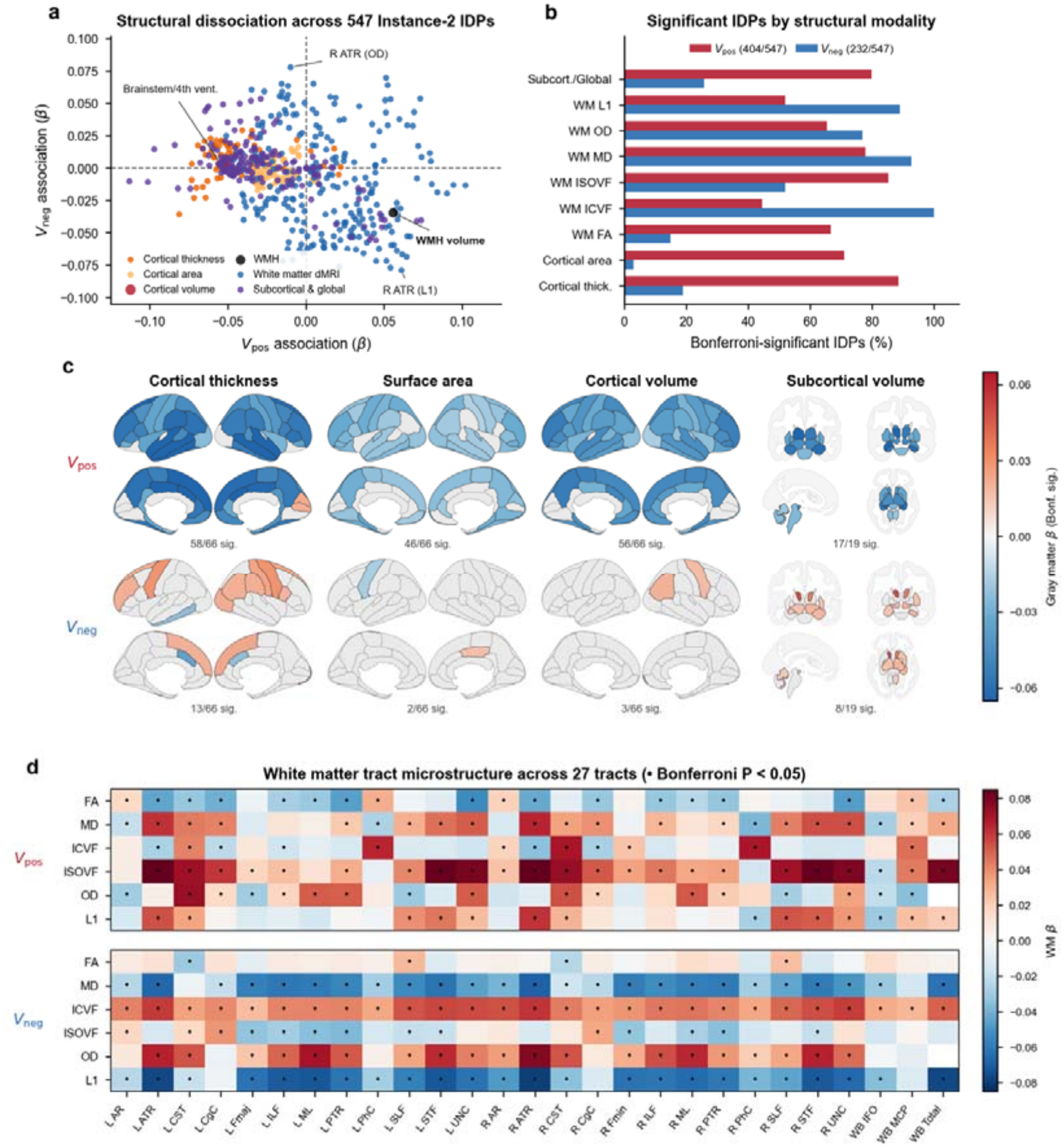
Macrostructural, cortical morphometric, and white matter microstructural correlates of Vpos and Vneg. a, Dissociation scatter plot of standardized regression coefficients (β) for Vpos versus Vneg across all 547 Instance-2 image-derived phenotypes (n = 35,367), colored by structural modality (black dot highlights total white matter hyperintensity volume; Supplementary Table S7). b, Percentage of IDPs surviving family-wise Bonferroni correction per structural modality (404/547 for Vpos; 232/547 for Vneg). c, Cortical (Desikan–Killiany, 66 parcels; lateral top, medial bottom) and subcortical (FreeSurfer aseg, 19 structures; coronal, sagittal, and axial views) gray matter maps showing only Bonferroni-significant standardized associations (β) with cortical thickness, surface area, cortical volume, and subcortical volume for Vpos (top row: 58/66, 46/66, 56/66, and 17/19 significant) and Vneg (bottom row: 13/66, 2/66, 3/66, and 8/19 significant); non-significant regions are shown in light grey. d, Standardized associations across 27 white matter tracts and six diffusion MRI/NODDI metrics (FA, MD, ICVF, ISOVF, OD, and L1) for Vpos (top) and Vneg (bottom); black dots denote family-wise Bonferroni P < 0.05.

### Genetic architecture of FC variability

To investigate the genetic basis of Vpos and Vneg, we performed genome-wide association studies (GWAS) across 8,605,439 variants in 19,130 British-ancestry participants with complete imaging and covariate data (Fig. 5a,c; Supplementary Fig. S5; Supplementary Table S8). For Vpos, 26 SNPs reached genome-wide significance (P < 5 × 10^-8^), all mapping to a single intergenic locus on chromosome 2q14.1 (lead SNP rs62158168, β = 0.00536 [0.078 s.d. per allele], s.e. = 0.00080, t = 6.70, P = 2.14 × 10^-11^; rs12616641 ranked second, P = 2.98 × 10^-11^), flanked by PAX8 and IGKV1OR2-108. Variants at this locus have previously been linked to resting-state functional connectivity (Foo et al., 2021; Zhao et al., 2022), insomnia and sleep duration (Jansen et al., 2019), sleep-related depressive symptoms, and diastolic blood pressure.

**Figure 5:**
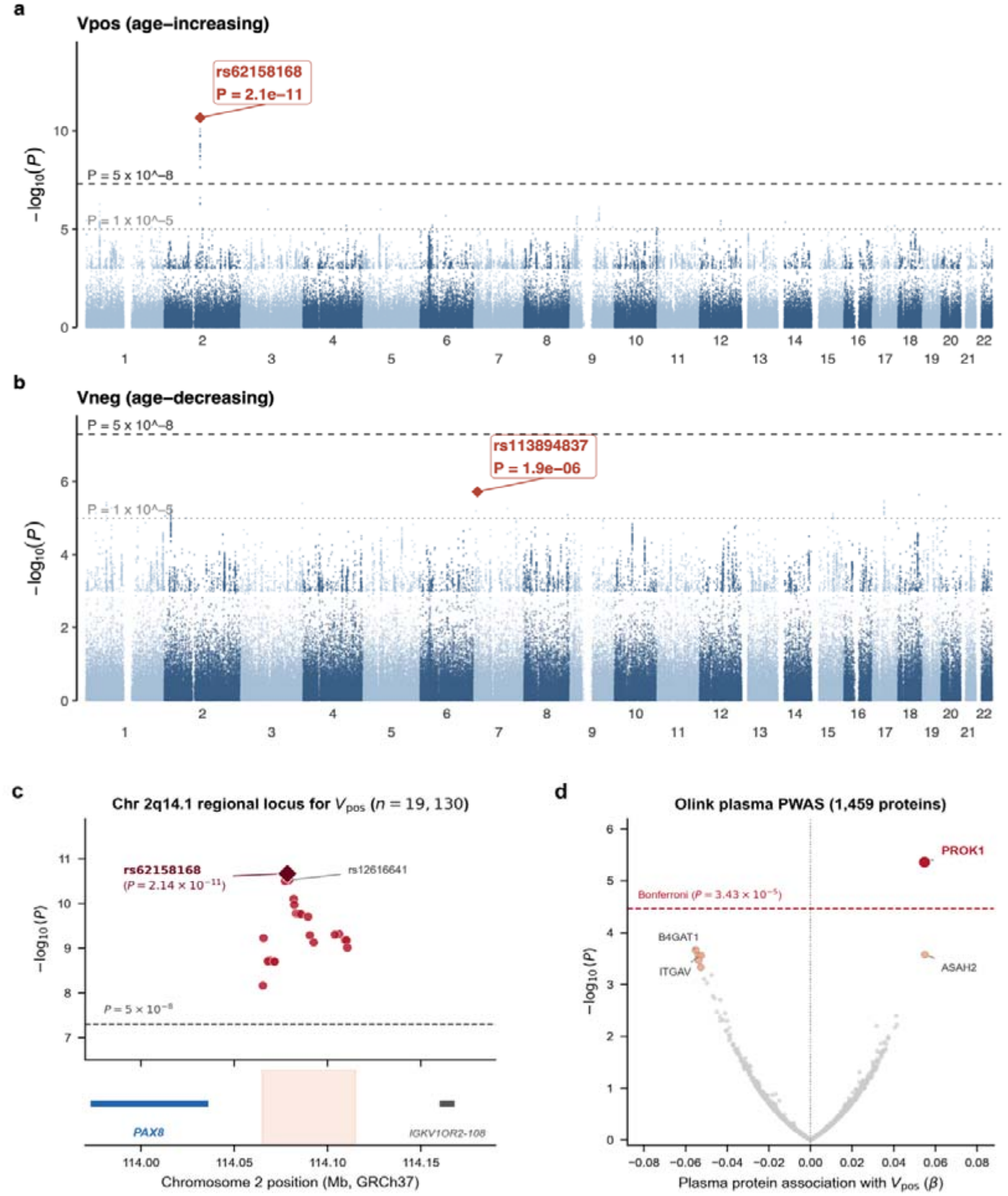
Genome-wide genetic architecture and plasma proteomic correlates of FC variability. a,b, Genome-wide Manhattan plots for Vpos (a) and Vneg (b) across 8,605,439 variants in 19,130 British-ancestry UK Biobank participants (dashed line, genome-wide significance P = 5 × 10^-8^; dotted line, suggestive threshold P = 1 × 10^-5^; Supplementary Table S8). c, Regional association plot of the chromosome 2q14.1 genomic risk locus for Vpos (lead SNP rs62158168, P = 2.14 × 10^-11^; rs12616641, P *= 2.98 × 10^-11^) with flanking genes PAX8 and IGKV1OR2-108 (GRCh37). d, Volcano plot of Olink plasma proteome-wide associations with Vpos across 1,459 measurable proteins (dashed line, Bonferroni P = 3.43 × 10^-5^; PROK1* β = 0.0547, P = 4.35 × 10^-6^; Supplementary Table S9).

No significant SNPs for Vneg were identified at the P < 5 × 10^-8^ threshold; at the suggestive threshold (P < 5 × 10^-6^), 10 suggestive SNPs were detected (Fig. 5b; Supplementary Table S8).

Observed-scale SNP-based heritability estimated via LD-score regression was modest for both Vpos (h^2^ = 0.0562, s.e.m. = 0.0256, P = 0.014) and Vneg (h^2^ = 0.0692, s.e.m. = 0.0240, P = 0.002; Supplementary Table S8), with genomic inflation intercepts near unity (0.999 and 0.996), confirming minimal population stratification.

### Plasma proteomic associations of FC variability

To identify circulating molecular correlates of age-related FC variability beyond common genetic variation, we next conducted a proteome-wide association study (PWAS) linking Vpos and Vneg to peripheral plasma protein levels. Across 1,459 plasma proteins measured in the imaging subsample (Fig. 5d; Supplementary Table S9), prokineticin 1 (PROK1) was the sole protein surviving Bonferroni correction (P < 3.43 × 10^-5^) for Vpos (β = 0.0547, t = 4.60, P = 4.35 × 10^-6^), whereas no plasma proteins survived correction for Vneg.

#### Blood and metabolic biomarker correlates of FC variability

To assess systemic physiological correlates independently of the behavioral PheWAS while accounting for body mass index, total intracranial volume, and the recruitment-to-imaging interval, we evaluated 136 numeric blood and urinary biomarkers from UK Biobank Category 717 against both composite scores using linear mixed-effects models (272 marker–score tests; Fig. 6a,b; Supplementary Table S10). Applying within-family Bonferroni FWE correction (P < 1.84 × 10^-4^) identified eight significant associations—four for Vpos and four for Vneg (with 12 additional associations surviving secondary FDR q < 0.05). For Vpos, higher erythrocyte indices were consistently linked to lower age-increasing connectivity variability, led by red blood cell count (β = −0.0374, t = −5.60, P = 2.14 × 10^-8^, P_Bonf = 5.83 × 10^-6^), haematocrit (β = −0.0291, t = −4.17, P = 3.04 × 10^-5^, P_Bonf = 8.27 × 10^-3^), and haemoglobin concentration (β = −0.0298, t = −4.15, P = 3.34 × 10^-5^, P_Bonf = 9.09 × 10^-3^), alongside lower urinary sodium (β = −0.0240, t = −4.20, P = 2.70 × 10^-5^, P_Bonf = 7.34 × 10^-3^). For Vneg, higher total protein (β = −0.0275, t = −4.73, P = 2.26 × 10^-6^, P_Bonf = 6.15 × 10^-4^), red blood cell count (β = −0.0298, t = −4.45, P = 8.44 × 10^-6^, P_Bonf = 2.29 × 10^-3^), and glucose (β = −0.0244, t = −4.17, P = 3.02 × 10^-5^, P_Bonf = 8.22 × 10^-3^) were inversely associated with Vneg, whereas serum phosphate was positively associated with Vneg (β = +0.0233, t = +3.89, P = 9.96 × 10^-5^, P_Bonf = 2.71 × 10^-2^).

**Figure 6:**
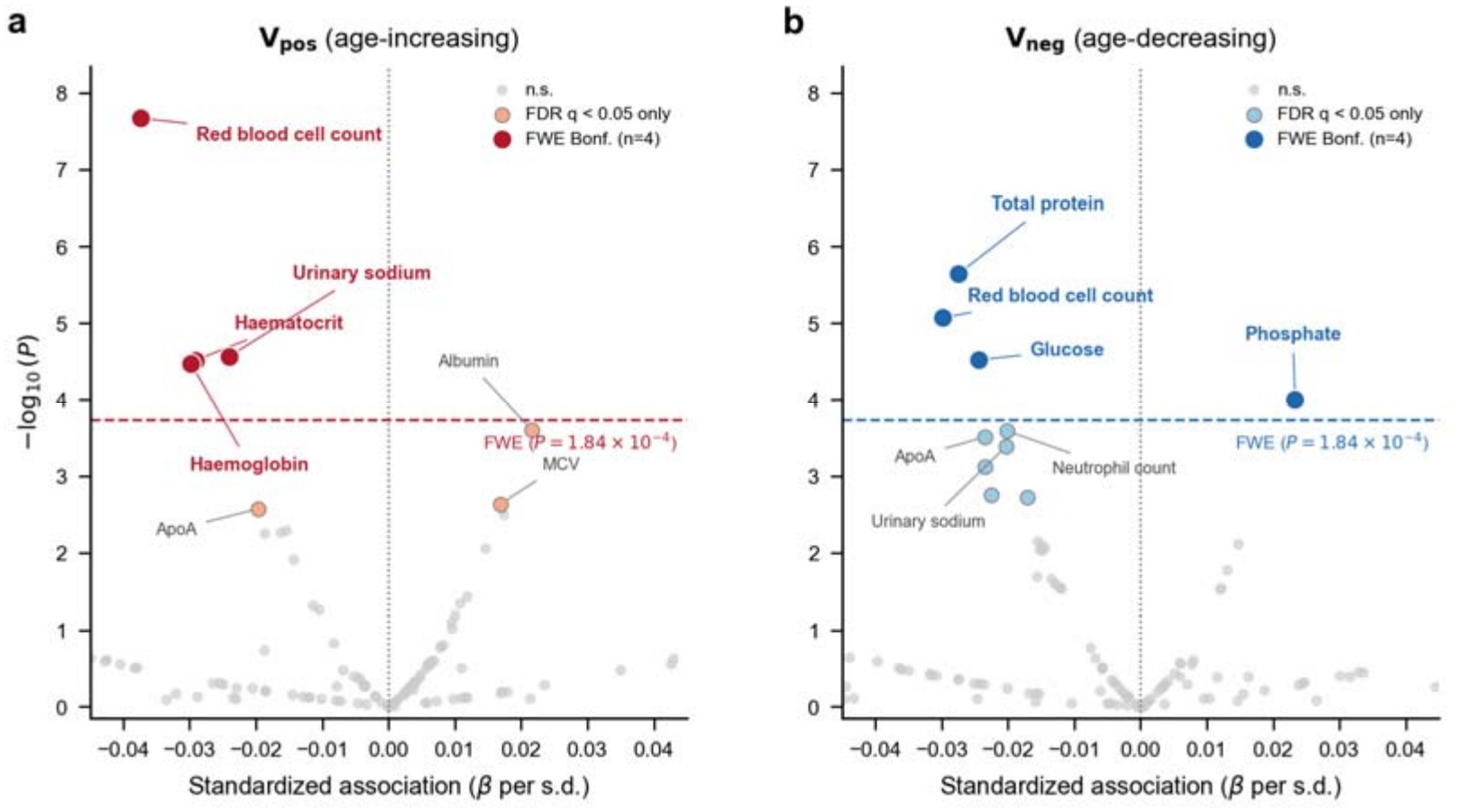
Targeted blood and metabolic biomarker correlates of Vpos and Vneg. a,b, Volcano plots of standardized linear mixed-effects associations (β per s.d.) across 136 numeric UK Biobank Category 717 blood and urine biomarkers for Vpos (a, red) and Vneg (b, blue), adjusting for age, age^2^, recruitment-to-imaging interval, sex, BMI, mean framewise displacement, ancestry, total intracranial volume, and assessment centre (random intercept; Supplementary Table S10). Dashed horizontal lines denote the within-family Bonferroni FWE threshold across all 272 marker–score tests (P = 0.05 / 272 = 1.84 × 10^-4^). Filled dark markers indicate FWE-significant biomarkers (4 for Vpos: red blood cell count, urinary sodium, haematocrit, haemoglobin; 4 for Vneg: total protein, red blood cell count, glucose, phosphate); lighter tinted markers indicate secondary Benjamini–Hochberg FDR q < 0.05 associations (e.g., albumin, MCV, apolipoprotein A, neutrophil count). Abbreviations: ApoA, apolipoprotein A; MCV, mean corpuscular volume.

#### Exploratory lifestyle mediation and prospective clinical disease risk

To test whether brain connectivity variability statistically mediates links between baseline lifestyle factors (Instance 0) and cognitive or mental health outcomes (general happiness and fluid intelligence), we fitted bootstrap mediation models (5,000 resamples; Fig. 7a; Supplementary Table S11). In prospective models evaluating outcomes at Instance 3 (n = 1,904–4,344), none of the 32 mediation paths reached statistical significance (all 95% bootstrap confidence intervals included zero; smallest P = 0.125). In exploratory cross-sectional models assessing outcomes concurrently with imaging at Instance 2 (n = 14,785–35,091), eight indirect paths were significant: baseline household income, sleep duration, smoking, BMI, and physical activity showed small indirect associations with general happiness via Vpos (all P < 0.001), while smoking, BMI, and education showed indirect associations with fluid intelligence via Vneg (P = 0.007–0.040). Thus, mediation evidence was confined to cross-sectional associations and did not establish prospective mediation.

**Figure 7:**
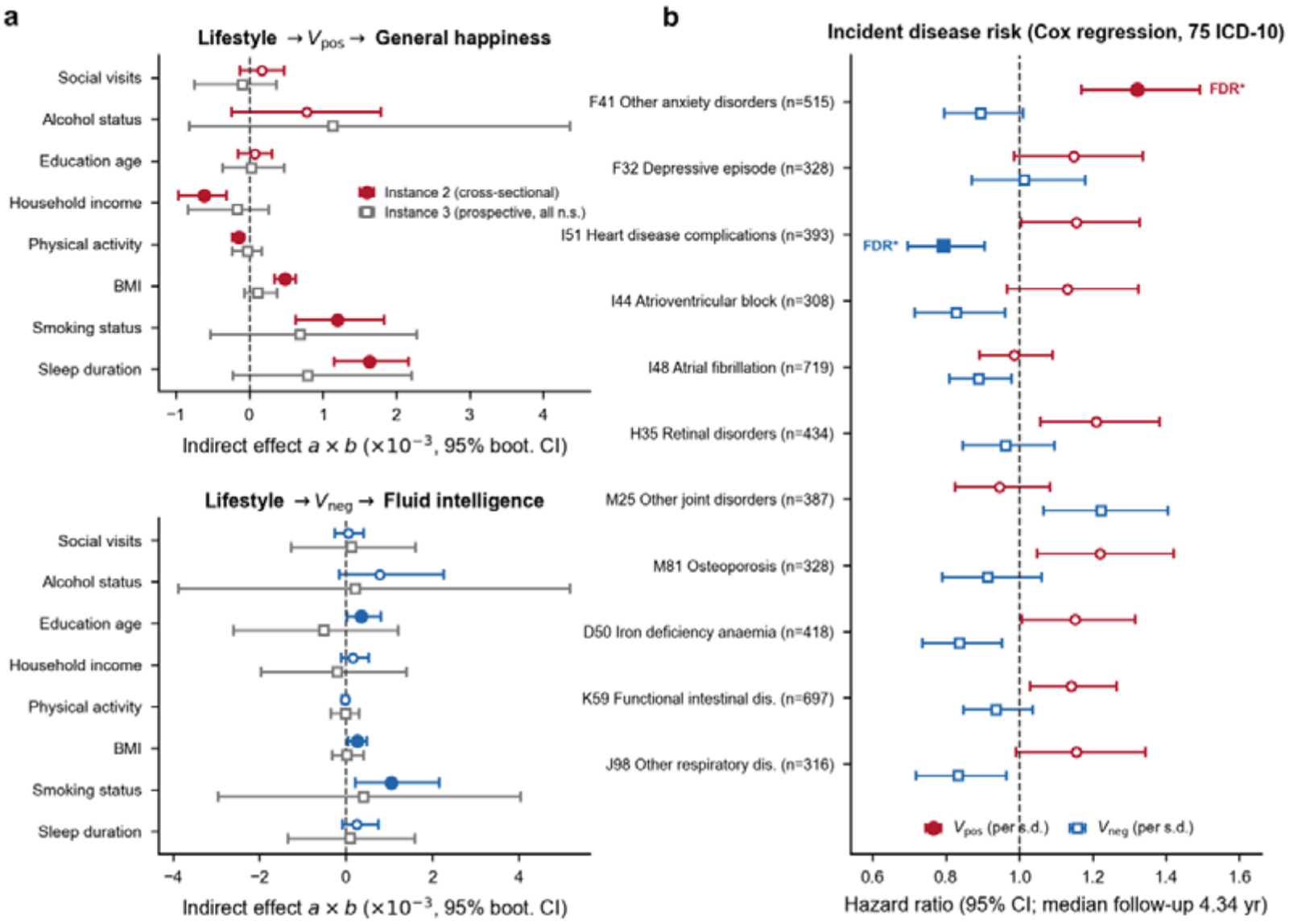
Exploratory lifestyle mediation and prospective clinical disease risk. a, Bootstrap mediation forest plots (5,000 resamples; indirect effect a × b with 95% percentile bootstrap CI) comparing cross-sectional outcomes at Instance 2 (filled circles, n = 14,785–35,091; 8 significant paths) with prospective outcomes at Instance 3 (open squares, n = 1,904–4,344; 0/32 significant) for lifestyle → Vpos → general happiness (top) and lifestyle → Vneg → fluid intelligence (bottom; Supplementary Table S11). b, Prospective Cox proportional hazards regression across 75 ICD-10 diagnoses (≥100 incident events; median follow-up 4.34 years; Supplementary Table S12). Hazard ratios and 95% CIs are shown per s.d. of Vpos (red) and Vneg (blue); filled markers and FDR* indicate Benjamini–Hochberg FDR < 0.05 (Vpos → F41 anxiety disorders, HR = 1.32; Vneg → I51 heart disease complications, HR = 0.79; F32 depressive episode was not significant, P = 0.077).

We further evaluated whether Vpos and Vneg predicted incident clinical diagnoses across 75 ICD-10 chapters (≥100 incident events each; median follow-up 4.34 years; Fig. 7b; Supplementary Table S12) using Cox proportional hazards models. After false-discovery-rate correction across 150 tests, higher Vpos predicted increased risk of incident other anxiety disorders (ICD-10 F41; HR = 1.32, 95% CI 1.17–1.49, P = 8 × 10^-6^), whereas higher Vneg was associated with lower risk of complications of heart disease (ICD-10 I51; HR = 0.79, 95% CI 0.70–0.91, P = 6 × 10^-4^). In contrast, Vpos did not significantly predict incident depressive episodes (ICD-10 F32; HR = 1.15, 95% CI 0.99–1.34, P = 0.077).

### Sensitivity analyses

To evaluate the robustness of the bidirectional aging gradient across analytical choices, we tested alternative cortical parcellations, sample splits, covariate specifications, nonlinear age terms, and global signal regression (GSR) (Supplementary Figs. S1–S4 and Supplementary Table S4). Across parcellation resolutions (Glasser 360 versus Schaefer 100, 200, and 400) (Schaefer et al., 2018), the spatial variability map was highly reproducible: projected onto the same cortical surface, group-mean maps correlated with Glasser 360 at Spearman rho = 0.52, 0.63, and 0.69 (all spin-test P < 0.001), within-participant median agreement rose from rho = 0.37 to 0.44 and 0.47, and subject-level Vpos and Vneg composite scores correlated closely with the Glasser scores (r = 0.80 and 0.83 for Schaefer 100; 0.94 and 0.94 for Schaefer 200; and 0.97 and 0.98 for Schaefer 400; Supplementary Figs. S1–S2). The 360-region age map was likewise stable across model specifications: random split-half estimation reproduced the t-map at r = 0.984 (Jaccard overlap = 0.93 for Vpos and 0.77 for Vneg), adding educational attainment and the Townsend deprivation index left the map virtually unchanged (r = 0.995), and a quadratic age term reached Bonferroni significance in only 17 of 360 parcels, indicating a predominantly linear gradient across mid-to-late adulthood (Supplementary Fig. S4). In contrast, applying GSR substantially altered the variability map: pipelines with and without GSR were negatively correlated within participants (median rho = −0.34; 86.5% of participants P < 0.05) and across regional age t-statistics (r = −0.67), with no parcel showing an age-related increase after GSR (its negative-age composite correlated −0.34 with primary Vpos and 0.10 with primary Vneg; Supplementary Fig. S3). Because GSR removes age- and arousal-related neural components of the global signal and mathematically introduces spurious anti-correlations across windows (Liu, Nalci, & Falahpour, 2017) (see more discussion in *Limitations*), all primary analyses above retained the ICA-FIX-denoised data without GSR (Murphy & Fox, 2017).

## Discussion

In this population-scale study of 36,861 UK Biobank adults, we demonstrate that brain aging does not uniformly erode functional dynamics, but instead reorganizes functional connectivity (FC) temporal variability in opposing directions along the cortical sensorimotor–association (S–A) axis. Specifically, aging was marked by increased variability in lower-order sensorimotor, auditory, and visual networks (Vpos) alongside decreased variability in higher-order frontoparietal and default-mode association networks (Vneg)—a bidirectional gradient that proved robust across parcellations, split-half subsamples, and socioeconomic adjustment while revealing a substantive boundary effect of global signal regression. Across multimodal imaging, phenomic, and molecular layers, these two trajectories exhibited distinct neurobiological and clinical signatures: elevated Vpos tracked widespread cortical atrophy, white matter hyperintensities, extracellular free-water expansion, an intergenic chromosome 2q14.1 locus near PAX8, circulating prokineticin 1 (PROK1), lower erythrocyte oxygen-carrying indices, poorer physical and mental health, and increased prospective risk of incident anxiety disorders. In contrast, higher Vneg tracked preserved cortical myelination and white matter axonal density, favorable metabolic profiles, superior fluid intelligence, healthier cardiac electrophysiology, and lower prospective risk of heart disease complications. Together, these findings establish regional FC variability as a bidirectionally organized, biologically tractable dimension of human brain aging with separable implications for neuropsychiatric vulnerability and cognitive–cardiovascular resilience.

Our study reveals that brain aging reshapes FC temporal variability along the cortical sensorimotor–association (S–A) axis (Fig. 2). Rather than a uniform global loss of neural dynamics, aging selectively elevates short-term connectivity fluctuations in unimodal sensorimotor, auditory, and visual cortices (Vpos) while diminishing dynamic variability in transmodal frontoparietal and default-mode association cortices (Vneg). Spatial alignment of this aging map with the principal functional gradient (Margulies et al., 2016), evolutionary cortical expansion, and aerobic glucose metabolism places dynamic FC aging squarely within the macroscale S–A organizational hierarchy (Sydnor et al., 2021). Conceptually, this bidirectional pattern mirrors the "last-in, first-out" principle of brain aging (Douaud et al., 2014): evolutionarily recent, metabolically demanding transmodal association hubs—whose moment-to-moment signal variability supports flexible cognitive state switching (Garrett, Kovacevic, McIntosh, & Grady, 2013)—progressively lose adaptive dynamic range, whereas primary sensorimotor regions exhibit age-related disinhibition and dedifferentiation (Koen & Rugg, 2019).

Consistent with this age-related divergence along the S–A axis, phenome-wide association analyses and cox regression revealed a parallel functional dissociation between Vpos and Vneg (Figs. 3 and 7). Elevated Vpos was disproportionately linked to somatic and neuropsychiatric burden—including adiposity, physical inactivity, prolonged sleep, depressive episodes, polypharmacy, and overall illness count—and prospectively predicted incident anxiety disorders (ICD-10 F41) over a median 4.34-year follow-up. These findings echo prior evidence linking cardiometabolic and somatic risk factors to heightened brain-aging vulnerability (Livingston et al., 2024) as well as reports of altered resting-state dynamic connectivity fluctuations in affective disorders (Kaiser et al., 2016). Conversely, Vneg showed a more focused association with higher fluid intelligence, lower nervousness, healthier cardiac electrophysiology, and reduced prospective risk of heart disease complications (ICD-10 I51), aligning with literature showing that greater moment-to-moment signal variability and dynamic network switching in higher-order association systems support preserved cognitive performance in older adulthood (Cabral et al., 2017; Garrett et al., 2013). Together, these patterns suggest that Vpos might primarily track physiological load and affective vulnerability, whereas Vneg might track preserved cognitive function and systemic cardiovascular health.

To examine the neuroanatomical correlates underlying these divergent profiles, we next linked Vpos and Vneg to cortical morphometry, subcortical volume, and white matter microstructure (Fig. 4; Supplementary Table S7). Crucially, even after controlling for chronological age, head size, and image quality, Vpos and Vneg mapped onto distinct neuroanatomical substrates that point to separable biological mechanisms (Fig. 4; Supplementary Table S7). Higher Vpos was accompanied by widespread frontotemporal cortical thinning, subcortical atrophy, elevated white matter hyperintensity (WMH) burden, and pervasive increases in white matter isotropic free-water fraction (ISOVF). In biophysical diffusion modeling, elevated ISOVF reflects extracellular free-water expansion linked to microvascular injury, blood–brain barrier leakage, and low-grade neuroinflammation (Cox et al., 2016; H. Zhang, Schneider, Wheeler-Kingshott, & Alexander, 2012). Together with macrostructural thinning in transmodal regulatory regions, this pattern suggests that weakened top-down cortical regulation and small-vessel white matter pathology might destabilize primary sensorimotor dynamics, manifesting as elevated short-term connectivity noise. In sharp contrast, Vneg was largely independent of gross cortical area or volume and instead tracked preserved cortical myelination (gray–white matter contrast), lower WMH burden, and higher intracellular volume fraction (ICVF)—a marker of axonal and neurite density (H. Zhang et al., 2012)—across virtually all major white matter tracts. Because higher-order association networks occupy the apex of the S–A hierarchy and rely on heavily myelinated, long-range association pathways to coordinate distributed brain states (Cox et al., 2016; Sydnor et al., 2021), maintaining dense axonal and myelin integrity appears essential for sustaining flexible dynamic reconfiguration in later life.

Integrating our cortical decoding, genetic, proteomic, and blood biomarker results suggests that neurovascular, neuromodulatory, and metabolic processes may jointly link peripheral physiology to macroscale brain dynamics (Figs. 2, 5, and 6). At the neuromodulatory level, Vpos aligned closely with cholinergic (VAChT) and monoaminergic (5-HTT, DAT) transporter topography, implicating ascending subcortical neuromodulatory systems that govern cortical arousal, excitability, and vascular tone. At the genetic and molecular levels, Vpos mapped to an intergenic chromosome 2q14.1 locus near PAX8—previously associated with intrinsic functional connectivity (Foo et al., 2021; Zhao et al., 2022), sleep duration and insomnia (Jansen et al., 2019), and blood pressure—and to circulating prokineticin 1 (PROK1), a secreted peptide involved in circadian and neuroendocrine signaling, angiogenesis, blood–brain barrier integrity, and neuroinflammation (Negri & Ferrara, 2018). Convergently, our targeted biomarker analyses revealed that lower red blood cell count, haemoglobin, and haematocrit—indices of systemic oxygen-carrying capacity and cerebrovascular perfusion previously linked to brain aging and dementia risk (Wolters et al., 2019)—were consistently associated with higher Vpos alongside lower urinary sodium, whereas Vneg covaried with circulating total protein, glucose, red blood cell count, and serum phosphate. Although individual effect sizes were modest and causality remains untested, these findings indicate that Vpos is more closely tied to neurovascular, circadian, and oxygen-transport physiology, whereas Vneg aligns with broader systemic metabolic balance.

From a translational perspective, our findings highlight both modifiable intervention pathways and critical analytical boundaries. Modifiable lifestyle and cardiometabolic factors—including physical activity, sleep duration, smoking, adiposity, and socioeconomic conditions—showed robust cross-sectional associations with Vpos and Vneg and indirect statistical paths to general happiness and fluid intelligence at imaging assessment (Fig. 7a). In the large Instance-2 imaging cohort, baseline lifestyle and socioeconomic factors (Instance 0) showed eight significant indirect associations—linking physical activity, sleep, smoking, BMI, and income to general happiness via Vpos, and smoking, BMI, and education to fluid intelligence via Vneg (Fig. 7a). Although these paths did not replicate prospectively in the much smaller Instance-3 subsample, they highlight a concurrent brain–lifestyle coupling that warrants testing in longer-term interventional studies. Even so, prior interventional work indicates that aerobic exercise and vascular risk management can preserve functional network plasticity and reduce late-life neuropsychiatric and dementia risk (Livingston et al., 2024; Voss et al., 2010). Accordingly, interventions targeting physical activity, sleep regulation, and cardiometabolic health may help attenuate Vpos-related physiological load while supporting Vneg-related cognitive reserve, positioning regional FC variability as a candidate intermediate biomarker for preventive brain-health trials.

## Limitations

Several limitations warrant consideration. First, our primary analyses are cross-sectional, and although UK Biobank includes a smaller repeat-imaging subsample, the relatively short ∼2–3-year inter-scan interval limits statistical power to estimate longitudinal slopes of dynamic fMRI variability; longer-term longitudinal imaging cohorts will be essential to establish within-person trajectories and causal mediation. Second, UK Biobank participants are healthier and more socioeconomically advantaged than the general population, and our GWAS was restricted to British-ancestry participants, necessitating replication in more diverse, multi-ancestry cohorts. Third, while our multi-omic associations with PAX8, PROK1, and erythrocyte/metabolic markers are biologically coherent, experimental validation and Mendelian randomization once larger multi-locus genetic instruments become available will be required to test causality. Fourth, our findings are sensitive to global signal regression (GSR), which inverted the regional aging variability gradient (Supplementary Fig. S3 and Table S4). Crucially, the global fMRI signal is not spatially uniform: it is disproportionately represented in primary sensorimotor and visual cortices and shows systematic, biologically meaningful shifts in topography across aging and arousal states (Liu et al., 2017; Nomi et al., 2024). Applying GSR in an aging study therefore might preferentially strip age-dependent neural variance from sensorimotor networks—the very regions driving Vpos—while mathematically introducing widespread anti-correlations across time windows (Murphy, Birn, Handwerker, Jones, & Bandettini, 2009). We therefore retained the non-GSR pipeline as our primary analysis; nevertheless, because variability computed with versus without GSR captures distinct neurophysiological quantities (Murphy & Fox, 2017), our conclusions should be interpreted specifically within the non-GSR framework. Despite these limitations, by integrating dynamic functional connectomics with structural MRI, multi-omics, phenome-wide profiling, and longitudinal clinical records in 36,861 adults, this study characterizes a bidirectional hierarchical organization of brain variability aging and links it to neurovascular, metabolic, and clinical correlates.

## Methods

### Ethics statement and study cohort

The UKB is a prospective cohort study involving ∼500,000 UK participants of aged 40 to 69 years at the time of recruitment (Sudlow et al., 2015). Participant data encompass genomic and imaging data, electronic health record linkages, biomarkers, as well as physical and anthropometric measurements. Detailed information can be found at https://biobank.ndph.ox.ac.uk/showcase/. Ethical approval for the UK Biobank study was granted by the North West Multi-centre Research Ethics Committee (11/NW/0382), and written informed consent was obtained from all participants. This study utilized UK Biobank data under application number 19542 (cohort QC funnel, demographics, and field identifiers are detailed in Supplementary Tables S1–S2).

### MRI data acquisition and Preprocessing

All UKB brain imaging data were acquired using 3T Siemens Skyra scanners with a standard 32-channel head coil. Further details are available in the online documentation: http://biobank.ctsu.ox.ac.uk/crystal/refer.cgi?id=2367 and http://biobank.ctsu.ox.ac.uk/crystal/refer.cgi?id=1977 (Alfaro-Almagro et al., 2018; Miller et al., 2016).

Resting-state BOLD data were acquired with a multi-band gradient echo EPI sequence, with an acquisition time of 6 min, for a total of 490 volumes, with a spatial resolution of 2.4 mm isotropic voxels (TE/TR 39/735 ms, MB 8, no in-plane acceleration, flip angle 52°, conventional fat saturation). Preprocessing steps (Alfaro-Almagro et al., 2018) consisted of the FSL MELODIC pipeline (EPI susceptibility distortion correction, gradient distortion correction, motion correction with FSL MCFLIRT, grand-mean intensity normalization, and high-pass temporal filtering) followed by an ICA + FIX step to suppress remaining artifact components. In addition to UKB quality control, participants with excessive head movement (average framewise displacement > 0.2mm, ID 25741) during scans were excluded.

### Computation of regional FC temporal variability

This study utilized regionally averaged resting-state BOLD time series from the UKB-connectomics data (Mansour L, Di Biase, Smith, Zalesky, & Seguin, 2023) (released in December 2023), derived from the Glasser 360 parcellation (Glasser et al., 2013) (ID 31016). Functional variability was computed for all 40,223 participants scanned at Instance 2 following the method developed by Zhang et al (J. Zhang et al., 2016). After excluding 3,362 participants with excessive head motion (mean framewise displacement > 0.2 mm), 36,861 participants were retained for all subsequent analyses.

Firstly, we partitioned the BOLD time series of the participants into *n* non-overlapping windows. Within the time window *i*, we employed the Pearson correlation coefficient as a measure of functional connectivity to derive the whole-brain functional network *F_i_*_,*k*_ (a *m×m* matrix), where *m* represents the number of nodes). The *F_i_*_,*k*_ characterizes the functional connectivity pattern of brain region *k* with all other regions in the whole brain during time window *i*. We defined the variability of brain region *k*, denoted as *V_k_*, as follows:

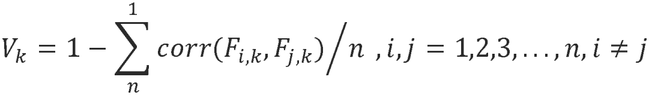

The portion after the minus sign calculates the similarity of the global functional connectivity pattern of brain region *k* across different time windows. Subtracting this value from 1 reflects the temporal variability of the global functional connectivity pattern of brain region *k*. Window lengths of 20 TR, 30 TR, 40 TR and 50 TR were selected to repeatedly calculate the variability to ensure that the results were not affected by the window length, and the final variability was averaged among the results obtained by all window lengths.

### Age effect analysis

We used a linear mixed model (using the *fitlme* function in MATLAB 2024a) to detect aging patterns of variability based on age at the time of brain scan (ID 21003, age at Instance 2). Sex (ID 31), race (ID 21000), head movement (ID 25741), signal-to-noise ratio (ID 25744) and total intracranial volume (ID 26521) were used as fixed effects, and centre (ID 54) as random effects. Participants missing any term were excluded model-wise (n = 35,367 for the 360-region age models), while the Vpos/Vneg scores use all 36,861 participants. Bonferroni correction was used to control I-type error.

### Annotations of cognitive and physiological functions for aging map of variability

To decode aging-related variability changes, we used neuromaps toolbox (Markello et al., 2022), which contains brain annotated maps of brain microstructure, function, electrophysiology, and receptors, to analyze variability associated with aging. We calculate the Pearson correlation coefficient between the aging map of variability (t-value map) and all brain annotation maps and compare the correlation coefficient with null distribution obtained by 10,000 rotations (i.e. spin permutation test) to obtain p-values.

Since neuromaps does not provide detailed decoding of cognitive processing, we further performed an meta-analytic decoding using the BrainStat (Larivière et al., 2023) context module based on 3,228 precomputed meta-analysis brain maps from Neurosynth (https://www.neurosynth.org/analyses/) to get which cognitive processes are involved in regions with variability affected by aging. As a large number of terms show significant correlation, we only select the terms with |r|>0.35(corresponding p<0.00001) for presentation and removed meaningless terms (such as numbers or single letters), terms correspond to brain region rather than cognitive processes (such as "striatum" and "occipital"), and terms with repetitive meanings (e.g. "sensorimotor" and "sensory-motor").

### Phenome-wide association study

A phenome-wide association study was conducted to examine associations between functional connectivity variability (Vpos and Vneg) and 7,888 distinct non-imaging, non-assay PHESANT outcome variables spanning 11 phenotypic domains measured in UK Biobank participants through clinical assessments, record linkage, and health and lifestyle questionnaires. The *PHESANT* package in R was used to perform this phenotypic scan (Millard, Davies, Gaunt, Davey Smith, & Tilling, 2018), which automatically selects linear, logistic, ordered logistic, or multinomial regression according to variable type. All analyses controlled for age at recruitment and at imaging, sex, assessment centre, mean framewise displacement and signal-to-noise ratio, and samples with missing values for each trait were excluded from the respective analysis. To avoid redundancy with dedicated imaging and biomarker analyses, neuroimaging fields, procedural/assessment-centre quality-control metrics (including ECG measurement method field 12323-0), and blood or urine assay categories (Blood assays, Urine assays, Assay results, and Infectious Diseases) were excluded from the PheWAS. Family-wise Bonferroni correction across all 7,888 retained outcomes (P < 6.34 × 10^-6^) was applied to control multiple comparisons (Supplementary Table S6).

### Blood and metabolic biomarkers

Blood and metabolic markers were taken from Category 717, which covers blood count (Category 100081), blood biochemistry (Category 17518), infectious diseases (Category 51428), NMR metabolomics (Category 220), proteomics (Category 1838) and neurobiomarkers (Category 163); the field identifiers and assay details are documented at https://biobank.ndph.ox.ac.uk/showcase/ukb/docs/biomarker_issues.pdf. Of the 453 assays in this category, 137 numeric markers were measured in the imaging subsample and 136 yielded estimable models (Supplementary Table S10). Variability was summarised by the two composite scores Vpos and Vneg. Each marker was tested against each outcome with a linear mixed model (*fitlme* function in MATLAB) that included age, age squared, the interval between recruitment and imaging, sex, BMI, mean framewise displacement, race (four dummy variables), total intracranial volume and a random intercept for assessment centre. Standardised effect sizes, t values and P values were obtained for all 272 marker–score combinations (136 markers × Vpos and Vneg). Primary significance was defined using within-family Bonferroni family-wise error (FWE) correction across all 272 tests (P < 0.05 / 272 = 1.84 × 10^-4^), with Benjamini–Hochberg false-discovery-rate (FDR q < 0.05) associations reported as secondary findings.

### Image-derived phenotypes

This study utilized image-derived phenotypes provided by UKB to estimate the relationship between variability and brain structure, encompassing structural indicators based on T1-weighted imaging and diffusion tensor imaging (DTI). The T1-weighted structural brain images were acquired using a 3D MPRAGE acquisition at 1 mm isotropic resolution with a 256 mm superior-inferior field of view. The preprocessing steps included gradient distortion correction, skull stripping, linear and nonlinear registration to MNI152 standard space, defacing, and Freesurfer-based cortical reconstruction and morphological indicators estimation (Fischl, 2012). Cortical thickness, surface area, and volume of 68 cortical regions based on the FreeSurfer aparc (category 192) atlas and volume of 40 subcortical regions based on the aseg (category 194) atlas were used in this study.

Diffusion-weighted MRI (dMRI) data were acquired using a multi-band spin echo EPI sequence, with an acquisition time of 7 min, with 100 unique diffusion sensitization directions distributed equally across two shells (b-values: 1000, 2000), and 5 b0 volumes, with a spatial resolution of 2 mm isotropic voxels (MB 3, no in-plane acceleration, TE/TR 92/3600 ms, partial Fourier 6/8, conventional fat saturation). 3 additional b0 volumes were acquired with reversed phase encoding direction to enable susceptibility field estimation. Preprocessing pipeline consists correction for eddy current, head motion, gradient distortion correction, FSL’s dtifit and using NODDI toolbox to generate microstructural parameters. Diffusion MRI weighted means based on 27 white matter tracts (category 135) including fractional anisotropy (FA), intra-cellular volume fraction (ICVF), iso-volumetric fraction (ISOVF), and eigenvalues L1, L2, L3, along with mean orientation (MO), mean diffusivity (MD), and orientation dispersion (OD) were used in this study.

We used linear mixed-effects models (*fitlme* function in MATLAB) across 547 Instance-2 IDPs (n = 35,367), entering Vpos and Vneg simultaneously with sex, age, race, mean framewise displacement, signal-to-noise ratio, and total intracranial volume (ID 26521) as fixed effects and assessment centre as a random intercept (family-wise Bonferroni correction; Supplementary Table S8). We evaluated the associations of Vpos and Vneg with the average thickness, surface area, cortical volume at the whole brain level, and the average FA, ICVF, ISOVF, L1, L2, L3, MO, MD, OD of all tracts. At the brain region level, Bonferroni correction was used. Due to the large number of results, the text only shows the thickness and surface area results at the brain region level and the changes of FA, ICVF and ISOVF at the tract level.

### GWAS and heritability

Genotype data were available for all 500,000 participants in the UK Biobank cohort. Detailed genotyping and quality-control procedures for the UK Biobank are available in a previous publication (Bycroft et al., 2018). We excluded single-nucleotide polymorphisms (SNPs) with call rates <95%, minor allele frequency <1%, or Hardy–Weinberg equilibrium P < 1 × 10^-6^ among British-ancestry imaging participants, retaining 8,605,439 variants and 19,130 participants with complete covariates. Genome-wide association analyses for Vpos and Vneg were performed using additive linear models in PLINK 2.0 (Chang et al., 2015), adjusting for sex, age, age squared, BMI, mean framewise displacement, signal-to-noise ratio, total intracranial volume, assessment centre, and the top 20 genetic principal components (ID 22009; Supplementary Table S9).

LD-score regression (LDSC v1.0.1) (Finucane et al., 2015) was used to estimate the observed-scale SNP-based heritability of Vpos and Vneg using HapMap3 SNPs (1,133,391 variants) and European-ancestry LD scores from the 1000 Genomes Project. Observed-scale SNP heritability was 0.0562 (s.e.m. = 0.0256) for Vpos and 0.0692 (s.e.m. = 0.0240) for Vneg (Supplementary Table S9).

### Plasma proteins

Plasma proteins from the UK Biobank Pharma Proteomics Project consortium (category 1839), Blood samples were collected in EDTA (9 mL) vacutainers, and fractioned to 850 μL aliquots of EDTA plasma, buffy coat, and red cells. The plasma samples were stored in a −80 °C freezer before being shipped on dry ice to Olink Analysis Service in Sweden. Proximity Extension Assay, in combination with Next-Generation Sequencing, was utilized to parallelly measure 2920 unique proteins from April 2021 through January 2022. Following stringent quality control (see details in https://biobank.ndph.ox.ac.uk/ukb/ukb/docs/PPP_Phase_1_QC_dataset_companion_doc.pdf), proteins were measured across four panels containing cardiometabolic, inflammation, neurology, and oncology proteins. Details on sample selection, in addition to processing and quality control information for the Olink assay, are provided in previous publications (Sun et al., 2023; Wik et al., 2021). Only 1,459 of these 2,920 proteins had measurable NPX values in the imaging subsample and were carried forward to association testing (Bonferroni threshold P < 3.43 × 10^-5^; Supplementary Table S10).

We used the linear mixed model (*fitlme* function in MATLAB) to exploring the potential effect of plasma protein for Vpos and Vneg, while sex, age, race, plasma protein sample batches (category 1839), fasting time (ID 74), assay batch and plate identifiers, blood pressure (ID 4079), plasma protein sampling time, and brain image sampling time difference (ID 21003 instance 2-instance 0), and centres (random effects) were taken as covariates.

### Mediation analysis

This study selected several key socioeconomic status and lifestyle variables (baseline/instance 0) to investigate their influence on brain variability (instance 2) and how this, in turn, affects future cognitive ability and mental health (instance 3), utilizing mediation models of the *lavaan* package (version 0.6) in R. The chosen baseline variables include socioeconomic status (Townsend deprivation index, ID 22189), family support (number of individuals in the household, ID 709), social support (frequency of friend and family visits, ID 1031), education level (age at which full-time education was completed, ID 845), sleep duration (ID 1160), smoking status (ID 20116), alcohol consumption status (ID 20117), body mass index (BMI, ID 21001), and physical activity (overall average acceleration, ID 90012). Outcomes were fluid intelligence (ID 20016) and general happiness (ID 4526), evaluated prospectively at Instance 3 (primary; n = 1,904–4,344) and concurrently at Instance 2 (exploratory; n = 14,785–35,091). Indirect effects (a × b) were tested using 5,000 percentile bootstrap resamples (Supplementary Table S11). Before the mediation analysis, covariates were removed from the mediating variables (Vpos and Vneg) using a linear mixed model (*lmerTest* function), with sex, age, race, and head movements as fixed effects and centres as a random effect, while effect of sex and age also removed from the outcome variable using linear regression (*lm* function of *psych* package).

### Cox Regression

To confirm whether variability is predictive of future risk of psychiatric disorders, we used the cox proportional hazard regression model, implemented through the *survival* package (Therneau, 2015) in R. Incident clinical diagnoses across all three-character ICD-10 codes with ≥100 incident events after imaging (75 diagnoses; median follow-up 4.34 years, censored at death or 31 October 2022) were analyzed after excluding prevalent cases prior to scanning. Standardized Vpos and Vneg were entered simultaneously, adjusting for sex, age, race, mean framewise displacement, and signal-to-noise ratio, stratified by assessment centre, with Benjamini–Hochberg FDR correction across all 150 tests (Supplementary Table S12).

### Multiple-testing correction

Correction was applied within each analysis family rather than across the whole study: 360 parcels for the age map and the network trajectories; 7,888 non-imaging, non-assay PHESANT outcomes for the PheWAS (Bonferroni P < 6.34 × 10^-6^); 547 Instance-2 image-derived phenotypes across cortical thickness, surface area, dMRI tracts, and volumetric measures (family-wise Bonferroni P < 4.57 × 10^-5^); genome-wide significance (P < 5 × 10^-8^) for GWAS; 1,459 plasma proteins for Olink PWAS (Bonferroni P < 3.43 × 10^-5^); 272 targeted blood and metabolic marker–score tests (136 numeric markers × Vpos and Vneg; within-family Bonferroni FWE P < 1.84 × 10^-4^, with Benjamini–Hochberg FDR q < 0.05 reported as secondary); and 150 Cox survival tests (75 ICD-10 diagnoses × Vpos and Vneg; Benjamini–Hochberg FDR). All P values are two-sided.

## Data availability

The UKB multimodal data used in the present study can be accessed upon application from UKB consortiums. Underlying NPX measures are available through the UK Biobank Research Analysis Portal (https://www.ukbiobank.ac.uk/enable-your-research). UKB has catalogued the dataset in category 1839, under ‘field 30900’, described in greater detail online (https://biobank.ndph.ox.ac.uk/showcase/label.cgi?id=1839). All data used for visualization in this document can be found in the source data files. The GWAS summary statistics can be found on the Figshare (10.6084/m9.figshare.35394124).

## Code availability

Codes used are part of standard software and tools. Additional details available in Methods. The main code used in this study can be found at https://github.com/XinRanWu/UKB_Variability.

## Supporting information

&#34917;&#20805;&#26448;&#26009;.docx

## Acknowledgements

J.Z. was supported by Science and Technology Innovation 2030 - Brain Science and Brain-Inspired Intelligence Project (STI2030-Major Projects 2021ZD0200204), and the State Key Laboratory of Neurobiology and Frontiers Center for Brain Science of Ministry of Education, Fudan University. X.W. was supported by the National Natural Science Foundation of China (no. 32500995) and by the State Key Laboratory of Medical Neurobiology and MOE Frontiers Center for Brain Science, and Institutes of Brain Science, Fudan University. J.F. was supported by the National Key Research and Development Program of China (no. 2019YFA0709502), the Shanghai Municipal Science and Technology Major Project (no. 2018SHZDZX01), the Shanghai Centre for Brain Science and Brain-Inspired Technology and the 111 Project (no. B18015). The funders had no role in study design, data collection and analysis, decision to publish or preparation of the manuscript. This study used the UK Biobank Resource under application number 19542. We thank all participants and researchers from the UK Biobank.

Data used in the preparation of this article were obtained from the UK Biobank.

## Author contributions

Z.C., Z.X.L. and Z.W.L. performed the data analysis and wrote the manuscript. X.W. performed the data analysis and wrote and revised the manuscript. J.Z. supervised the study and revised the manuscript. S.P., R.Z., N.K., Y.L. and J.F. revised the manuscript. All authors read and approved the final manuscript.

## Conflict of interests

The authors declare no competing interests.

## Notes

### Competing Interest Statement

The authors have declared no competing interest.

## References

Alfaro-Almagro, F., Jenkinson, M., Bangerter, N. K., Andersson, J. L. R., Griffanti, L., Douaud, G., … Smith, S. M. (2018). Image processing and Quality Control for the first 10,000 brain imaging datasets from UK Biobank. Neuroimage, 166, 400–424. doi:10.1016/j.neuroimage.2017.10.034

Battaglia, D., Boudou, T., Hansen, E. C. A., Lombardo, D., Chettouf, S., Daffertshofer, A., … Jirsa, V. (2020). Dynamic functional connectivity between order and randomness and its evolution across the human adult lifespan. Neuroimage, 222, 117156.

Bullmore, E., & Sporns, O. (2009). Complex brain networks: graph theoretical analysis of structural and functional systems. Nature Reviews Neuroscience, 10(3), 186–198.

Bycroft, C., Freeman, C., Petkova, D., Band, G., Elliott, L. T., Sharp, K., … O’Connell, J. (2018). The UK Biobank resource with deep phenotyping and genomic data. Nature, 562(7726), 203–209.

Cabral, J., Kringelbach, M. L., & Deco, G. (2017). Functional connectivity dynamically evolves on multiple time-scales over a static structural connectome: Models and mechanisms. Neuroimage, 160, 84–96. doi:10.1016/j.neuroimage.2017.03.045

Chang, C. C., Chow, C. C., Tellier, L. C., Vattikuti, S., Purcell, S. M., & Lee, J. J. (2015). Second-generation PLINK: rising to the challenge of larger and richer datasets. Gigascience, 4(1), s13742–13015–10047–13748.

Cox, S. R., Ritchie, S. J., Tucker-Drob, E. M., Liewald, D. C., Hagenaars, S. P., Davies, G., … Deary, I. J. (2016). Ageing and brain white matter structure in 3,513 UK Biobank participants. Nat Commun, 7(1), 13629.

Damaraju, E., Allen, E. A., Belger, A., Ford, J. M., McEwen, S., Mathalon, D. H., … Preda, A. (2014). Dynamic functional connectivity analysis reveals transient states of dysconnectivity in schizophrenia. NeuroImage: Clinical, 5, 298–308.

Deary, I. J., Weiss, A., & Batty, G. D. (2010). Intelligence and personality as predictors of illness and death: How researchers in differential psychology and chronic disease epidemiology are collaborating to understand and address health inequalities. Psychological science in the public interest, 11(2), 53–79.

Douaud, G., Groves, A. R., Tamnes, C. K., Westlye, L. T., Duff, E. P., Engvig, A., … Monsch, A. U. (2014). A common brain network links development, aging, and vulnerability to disease. Proceedings of the National Academy of Sciences, 111(49), 17648–17653.

Finucane, H. K., Bulik-Sullivan, B., Gusev, A., Trynka, G., Reshef, Y., Loh, P.-R., … The, R. C. (2015). Partitioning heritability by functional annotation using genome-wide association summary statistics. Nature genetics, 47(11), 1228–1235. doi:10.1038/ng.3404

Fischl, B. (2012). FreeSurfer. Neuroimage, 62(2), 774–781.

Foo, H., Thalamuthu, A., Jiang, J., Koch, F. C., Mather, K. A., Wen, W., & Sachdev, P. S. (2021). Novel genetic variants associated with brain functional networks in 18,445 adults from the UK Biobank. Scientific reports, 11(1), 14633.

Garrett, D. D., Kovacevic, N., McIntosh, A. R., & Grady, C. L. (2013). The modulation of BOLD variability between cognitive states varies by age and processing speed. Cereb Cortex, 23(3), 684–693.

Glasser, M. F., Sotiropoulos, S. N., Wilson, J. A., Coalson, T. S., Fischl, B., Andersson, J. L., … Jenkinson, M. (2013). The minimal preprocessing pipelines for the Human Connectome Project. Neuroimage, 80, 105–124.

Hill, J., Inder, T., Neil, J., Dierker, D., Harwell, J., & Van Essen, D. (2010). Similar patterns of cortical expansion during human development and evolution. Proceedings of the National Academy of Sciences, 107(29), 13135–13140.

Jansen, P. R., Watanabe, K., Stringer, S., Skene, N., Bryois, J., Hammerschlag, A. R., … Nagel, M. (2019). Genome-wide analysis of insomnia in 1,331,010 individuals identifies new risk loci and functional pathways. Nature genetics, 51(3), 394–403.

Kaiser, R. H., Whitfield-Gabrieli, S., Dillon, D. G., Goer, F., Beltzer, M., Minkel, J., … Pizzagalli, D. A. (2016). Dynamic resting-state functional connectivity in major depression. Neuropsychopharmacology, 41(7), 1822–1830.

Koen, J. D., & Rugg, M. D. (2019). Neural dedifferentiation in the aging brain. Trends in cognitive sciences, 23(7), 547–559.

Larivière, S., Bayrak, Ş., Vos de Wael, R., Benkarim, O., Herholz, P., Rodriguez-Cruces, R., … Bernhardt, B. C. (2023). BrainStat: A toolbox for brain-wide statistics and multimodal feature associations. Neuroimage, 266, 119807. 10.1016/j.neuroimage.2022.119807

Liu, T. T., Nalci, A., & Falahpour, M. (2017). The global signal in fMRI: Nuisance or Information? Neuroimage, 150, 213–229.

Livingston, G., Huntley, J., Liu, K. Y., Costafreda, S. G., Selbæk, G., Alladi, S., … Mukadam, N. (2024). Dementia prevention, intervention, and care: 2024 report of the Lancet standing Commission. Lancet, 404(10452), 572–628. doi:10.1016/s0140-6736(24)01296-0

Mansour L, S., Di Biase, M. A., Smith, R. E., Zalesky, A., & Seguin, C. (2023). Connectomes for 40,000 UK Biobank participants: A multi-modal, multi-scale brain network resource. Neuroimage, 283, 120407. 10.1016/j.neuroimage.2023.120407

Margulies, D. S., Ghosh, S. S., Goulas, A., Falkiewicz, M., Huntenburg, J. M., Langs, G., … Petrides, M. (2016). Situating the default-mode network along a principal gradient of macroscale cortical organization. Proceedings of the National Academy of Sciences, 113(44), 12574–12579.

Markello, R. D., Hansen, J. Y., Liu, Z.-Q., Bazinet, V., Shafiei, G., Suárez, L. E., … Satterthwaite, T. D. (2022). Neuromaps: structural and functional interpretation of brain maps. Nat Methods, 19(11), 1472–1479.

Mendez, M. F. (2017). Early-Onset Alzheimer Disease. Neurol Clin, 35(2), 263–281. doi:10.1016/j.ncl.2017.01.005

Millard, L. A. C., Davies, N. M., Gaunt, T. R., Davey Smith, G., & Tilling, K. (2018). Software Application Profile: PHESANT: a tool for performing automated phenome scans in UK Biobank. In: Oxford University Press.

Miller, K. L., Alfaro-Almagro, F., Bangerter, N. K., Thomas, D. L., Yacoub, E., Xu, J., … Smith, S. M. (2016). Multimodal population brain imaging in the UK Biobank prospective epidemiological study. Nat Neurosci, 19(11), 1523–1536. doi:10.1038/nn.4393

Mueller, S., Wang, D., Fox, M. D., Yeo, B. T. T., Sepulcre, J., Sabuncu, M. R., Liu, H. (2013). Individual variability in functional connectivity architecture of the human brain. Neuron, 77(3), 586–595.

Murphy, K., Birn, R. M., Handwerker, D. A., Jones, T. B., & Bandettini, P. A. (2009). The impact of global signal regression on resting state correlations: are anti-correlated networks introduced? Neuroimage, 44(3), 893–905.

Murphy, K., & Fox, M. D. (2017). Towards a consensus regarding global signal regression for resting state functional connectivity MRI. Neuroimage, 154, 169–173.

Negri, L., & Ferrara, N. (2018). The Prokineticins: Neuromodulators and Mediators of Inflammation and Myeloid Cell-Dependent Angiogenesis. Physiol Rev, 98(2), 1055–1082. doi:10.1152/physrev.00012.2017

Nomi, J. S., Bzdok, D., Li, J., Bolt, T., Chang, C., Kornfeld, S., Uddin, L. Q. (2024). Systematic cross-sectional age-associations in global fMRI signal topography. Imaging Neuroscience, 2, imag–2.

Preti, M. G., Bolton, T. A., & Van De Ville, D. (2016). The dynamic functional connectome: State-of-the-art and perspectives. Neuroimage, S1053811916307881.

Schaefer, A., Kong, R., Gordon, E. M., Laumann, T. O., Zuo, X.-N., Holmes, A. J., … Yeo, B. T. T. (2018). Local-global parcellation of the human cerebral cortex from intrinsic functional connectivity MRI. Cereb Cortex, 28(9), 3095–3114.

Sudlow, C., Gallacher, J., Allen, N., Beral, V., Burton, P., Danesh, J., … Landray, M. (2015). UK biobank: an open access resource for identifying the causes of a wide range of complex diseases of middle and old age. PLoS medicine, 12(3), e1001779.

Sun, B. B., Chiou, J., Traylor, M., Benner, C., Hsu, Y.-H., Richardson, T. G., … Vasquez-Grinnell, S. G. (2023). Plasma proteomic associations with genetics and health in the UK Biobank. Nature, 622(7982), 329–338.

Sydnor, V. J., Larsen, B., Bassett, D. S., Alexander-Bloch, A., Fair, D. A., Liston, C., … Roalf, D. R. (2021). Neurodevelopment of the association cortices: Patterns, mechanisms, and implications for psychopathology. Neuron, 109(18), 2820–2846.

Therneau, T. (2015). A package for survival analysis in R. R package version, 2(7), 2014.

Voss, M. W., Prakash, R. S., Erickson, K. I., Basak, C., Chaddock, L., Kim, J. S., … White, S. M. (2010). Plasticity of brain networks in a randomized intervention trial of exercise training in older adults. Front Aging Neurosci, 2, 32.

Wasay, M., Grisold, W., Carroll, W., & Shakir, R. (2016). World Brain Day 2016: celebrating brain health in an ageing population. The Lancet Neurology, 15(10), 1008. doi:10.1016/S1474-4422(16)30171-5

Wik, L., Nordberg, N., Broberg, J., Björkesten, J., Assarsson, E., Henriksson, S., … Liljeroth, E. (2021). Proximity extension assay in combination with next-generation sequencing for high-throughput proteome-wide analysis. Molecular & Cellular Proteomics, 20.

Wolters, F. J., Zonneveld, H. I., Licher, S., Cremers, L. G. M., Heart Brain Connection Collaborative Research, G., Ikram, M. K., … Ikram, M. A. (2019). Hemoglobin and anemia in relation to dementia risk and accompanying changes on brain MRI. Neurology, 93(9), e917–e926.

Wyss-Coray, T. (2016). Ageing, neurodegeneration and brain rejuvenation. Nature, 539(7628), 180–186. doi:10.1038/nature20411

Yeo, B. T., Krienen, F. M., Sepulcre, J., Sabuncu, M. R., Lashkari, D., Hollinshead, M., … Polimeni, J. R. (2011). The organization of the human cerebral cortex estimated by intrinsic functional connectivity. Journal of Neurophysiology.

Zhang, H., Schneider, T., Wheeler-Kingshott, C. A., & Alexander, D. C. (2012). NODDI: practical in vivo neurite orientation dispersion and density imaging of the human brain. Neuroimage, 61(4), 1000–1016.

Zhang, J., Cheng, W., Liu, Z., Zhang, K., Lei, X., Yao, Y., … Lu, G. (2016). Neural, electrophysiological and anatomical basis of brain-network variability and its characteristic changes in mental disorders. Brain, 139(8), 2307–2321.

Zhao, B., Li, T., Smith, S. M., Xiong, D., Wang, X., Yang, Y., … Matoba, N. (2022). Common variants contribute to intrinsic human brain functional networks. Nature genetics, 54(4), 508–517.

