## Supplementary material for "Aging Reshapes Brain Variability Gradients and Their Cognitive-Health Implications in 36,861 Adults": &#34917;&#20805;&#26448;&#26009;.docx

**Supporting Information**

### 1. Supplementary Methods

#### 1.1. MRI data acquisition and preprocessing

All UK Biobank (UKB) brain imaging data were acquired on identical 3T Siemens Skyra scanners with a standard 32-channel head coil (http://biobank.ctsu.ox.ac.uk/crystal/refer.cgi?id=2367 and http://biobank.ctsu.ox.ac.uk/crystal/refer.cgi?id=1977). Resting-state blood-oxygen-level-dependent (BOLD) data were acquired with a multiband gradient-echo echo-planar imaging sequence: 490 volumes, 2.4 mm isotropic voxels, TE = 39 ms, TR = 735 ms, multiband acceleration factor 8, flip angle 52 degrees, no in-plane acceleration. Preprocessing followed the standard UKB pipeline (FSL MELODIC): EPI susceptibility distortion correction, gradient non-linearity correction, rigid-body motion correction with MCFLIRT, grand-mean intensity normalisation, high-pass temporal filtering (> 0.01 Hz), and ICA-based denoising with FIX. Participants with a mean frame-wise displacement above 0.2 mm were excluded.

Cortical parcels followed the Glasser 360-area atlas. Schaefer atlases with 100, 200 and 400 parcels were used in the parcellation sensitivity analysis. For surface comparisons, parcel vectors were projected onto the fsaverage5 surface (20,484 vertices) with parcel_to_surface, and vertices outside the cortex (value 0) were set to missing.

#### 1.2. Regional connectivity variability

Time-varying functional connectivity was estimated with sliding windows. For each window, the blood-oxygen-level-dependent time series of each parcel was correlated with every other parcel, giving a 360-valued connectivity profile per parcel. Regional variability was defined as one minus the mean correlation between the connectivity profiles of the same parcel across windows, so that a region whose whole-brain coupling pattern changes more across time has higher variability. Windows of 20, 30, 40 and 50 repetition times (TR) were computed and averaged, and the resulting four-window average was used throughout; because the metric is defined on the averaged windows, no single-window comparison is possible.

#### 1.3. Age model and definition of Vpos and Vneg

Region-wise linear mixed models were fitted to each of the 360 parcels: variability ~ age + sex + race (four dummy variables) + head motion + signal-to-noise ratio + total intracranial volume + (1 | assessment centre). Age was the exposure of interest. Standardised coefficients, t values and P values were obtained for every parcel and Bonferroni-corrected across 360 tests. Vpos was defined as the mean variability of parcels with a significant positive age effect and Vneg as the mean variability of parcels with a significant negative age effect. The re-estimated masks contained 193 Vpos and 75 Vneg parcels and overlapped the published masks almost completely (190 and 75 parcels).

#### 1.4. Sensitivity analyses

Parcellation. Glasser 360 was compared with Schaefer 100, 200 and 400. Four quantities were computed: (i) the correlation between group-mean maps after projection to fsaverage5, with significance from a surface-based spin test (5,000 rotations) using Spearman correlation; (ii) the distribution of vertex-level Spearman correlations computed within each participant; (iii) the age-effect model refitted in each parcellation and compared with the Glasser map; and (iv) the agreement of the Vpos and Vneg scores derived from each parcellation's own mask (4 x 4 correlation matrix).

Global signal regression. The same variability pipeline was repeated on data processed with and without global signal regression, and the same four quantities were computed, with the group-mean comparison again evaluated by the spin test.

Specification checks. Three further checks were applied to the age map: (i) split-half reproducibility, in which participants were randomly divided into two halves and the age map was estimated independently in each, quantified by the correlation of the two t maps and by the Jaccard overlap of the Vpos and Vneg masks; (ii) adjustment for socioeconomic position, adding age at completion of full-time education and the Townsend deprivation index to the model; and (iii) a quadratic age term, with age centred before squaring to limit collinearity, fitted both as a covariate (linear effect adjusted for curvature) and as the exposure (curvature adjusted for the linear term).

#### 1.5. Multiple testing

Correction was applied within each analysis family rather than across the whole study: 360 Glasser parcels for the cortical age map (Bonferroni P < 1.39 × 10^-4^); 10,000 spin permutations for neuromaps spatial decoding (two-sided P_spin < 0.05); 7,888 non-imaging, non-assay PHESANT outcomes for the PheWAS (Bonferroni P < 6.34 × 10^-6^); 547 Instance-2 image-derived phenotypes across cortical thickness, surface area, cortical and subcortical volumes, WMH, and dMRI/NODDI tracts (family-wise Bonferroni across 547 × 2 = 1,094 tests, P < 4.57 × 10^-5^); genome-wide significance (P < 5 × 10^-8^) across 8,605,439 autosomal variants for GWAS; 1,459 plasma proteins for Olink PWAS (Bonferroni P < 3.43 × 10^-5^); 272 targeted blood and metabolic marker–score tests (136 numeric Category 717 markers × Vpos and Vneg; within-family Bonferroni FWE P < 1.84 × 10^-4^, with Benjamini–Hochberg FDR q < 0.05 reported as secondary); and 150 Cox proportional hazards survival tests (75 incident ICD-10 diagnoses × Vpos and Vneg; Benjamini–Hochberg FDR q < 0.05). All P values are two-sided.

#### 1.6. Genome-wide association study

Genome-wide association analyses were run in PLINK 2.0 (v2.00a6LM) on British-ancestry participants with both genome-wide genotyping and resting-state imaging data. Of the participants passing the ancestry filter, 19,130 had complete covariates and entered the analysis. Variants with a call rate below 95%, minor-allele frequency below 1%, or Hardy-Weinberg equilibrium P < 1 x 10-6 were excluded, leaving 8,605,439 variants. Vpos and Vneg were analysed with additive linear models adjusting for sex, age, age squared, BMI, mean frame-wise displacement, signal-to-noise ratio, total intracranial volume, assessment centre and the first 20 genetic principal components. Genome-wide significance was set at P < 5 x 10-8.

#### 1.7. SNP-based heritability

Observed-scale SNP-based heritability of Vpos and Vneg was estimated with LD-score regression (LDSC v1.0.1) using HapMap3 SNPs and European-ancestry LD scores from the 1000 Genomes Project (Supplementary Table S8).

#### 1.8. Phenome-wide association study

Phenome-wide association analyses were performed with the PHESANT package in R, relating Vpos and Vneg to 7,888 distinct non-imaging, non-assay PHESANT outcome variables spanning 11 phenotypic domains covering clinical assessments, record linkage, and health and lifestyle questionnaires. All analyses controlled for age at recruitment and at imaging, sex, assessment centre, mean framewise displacement, and signal-to-noise ratio, and participants missing a given trait were excluded from that analysis. Neuroimaging fields, procedural/assessment-centre quality-control metrics (including field 12323-0), and blood or urine assay categories (Blood assays, Urine assays, Assay results, and Infectious Diseases; evaluated separately in Section 1.13) were excluded. Family-wise Bonferroni correction across all 7,888 outcomes (P < 6.34 × 10^-6^) was applied (Supplementary Table S6).

#### 1.9. Brain structure and microstructure

Associations between Vpos/Vneg and 547 Instance-2 image-derived phenotypes (cortical thickness, area and volume from T1-weighted imaging; fractional anisotropy and diffusivity indices from diffusion MRI; white-matter hyperintensity volume) were estimated with linear mixed models including sex, age, race, head motion, signal-to-noise ratio and total intracranial volume as fixed effects and assessment centre as a random intercept. Correction was applied within each image-derived phenotype family.

#### 1.10. Plasma proteome

Plasma proteins from the UK Biobank Pharma Proteomics Project (Category 1839) were measured by proximity extension assay in EDTA plasma; 2,920 assays were released and 1,459 had measurable values in the imaging subsample. Each protein was tested against Vpos and Vneg with a linear mixed model including sex, age, race, sample batch, fasting time, assay plate and centre. Bonferroni correction used 0.05/1,459 = 3.43 x 10-5.

#### 1.11. Cox proportional hazards models

Incident diagnoses were analysed with Cox proportional hazards models implemented with the survival package in R, for every three-character ICD-10 code with at least 100 incident events (75 diagnoses; 150 tests). Follow-up ran from the imaging visit to the first recorded diagnosis, with censoring at death or the end of hospital-record linkage (31 October 2022); participants diagnosed before imaging were excluded. Models included Vpos and Vneg per standard deviation, sex, age, race, head motion, signal-to-noise ratio and strata by assessment centre. Hazard ratios are reported with false-discovery-rate correction across the 150 tests, and proportional-hazards assumptions were checked with Schoenfeld residuals.

#### 1.12. Mediation analysis

Bootstrap mediation models tested whether Vpos or Vneg statistically mediated associations between baseline lifestyle factors (Instance 0) and cognitive or mental-health outcomes. The mediator was residualised on sex, age at both time points, head motion, signal-to-noise ratio and centre, and the outcome on sex and age. Indirect effects were estimated as the product of the exposure-mediator and mediator-outcome paths with 5,000 bootstrap resamples and percentile confidence intervals. Models were fitted with outcomes at Instance 3 (prospective; 32 paths) and, as a cross-sectional sensitivity analysis, at Instance 2 (32 paths).

#### 1.13. Blood and metabolic biomarkers

Blood and metabolic markers were taken from Category 717 (blood count, blood biochemistry, infectious diseases, NMR metabolomics, proteomics, and neurobiomarkers); of 453 assays, 137 numeric markers were measured in the imaging subsample and 136 yielded estimable models. Each marker was tested against Vpos and Vneg with a linear mixed model including age, age squared, the interval between recruitment and imaging, sex, BMI, mean frame-wise displacement, race (four dummy variables), total intracranial volume, and a random intercept for assessment centre. Standardised effect sizes, t values, and P values were obtained for all 272 marker–score combinations (136 markers × Vpos and Vneg). Primary significance was defined by within-family Bonferroni FWE correction (P < 0.05 / 272 = 1.84 × 10^-4^), with Benjamini–Hochberg FDR q < 0.05 reported as secondary (Supplementary Table S10).

### 2. Supplementary Results

#### 2.1. Parcellation robustness

The age-related variability gradient was recovered with every atlas, and agreement increased with the number of parcels. At the vertex level the group-mean maps correlated with the Glasser map at rho = 0.52 (Schaefer 100), 0.63 (Schaefer 200) and 0.69 (Schaefer 400), each with a spin-test P < 0.001. Within participants the median vertex-level correlation was 0.37, 0.44 and 0.47 respectively (Supplementary Table S4; Supplementary Figs. S1–S2). The same ordering held for the regional age maps and for the Vpos and Vneg scores: the Vpos score correlated 0.80, 0.94 and 0.97 with the Glasser Vpos, and the Vneg score 0.83, 0.94 and 0.98 with the Glasser Vneg. The number of significant parcels scaled with atlas resolution (27 / 47 for Schaefer 100, 79 / 78 for Schaefer 200 and 197 / 114 for Schaefer 400, Vpos / Vneg).

#### 2.2. Global signal regression

Global signal regression changed the quantity being measured rather than adding noise. The two pipelines were anti-correlated at the individual level: the median within-participant Spearman correlation between the 360-region profiles was -0.34 (IQR -0.52 to -0.14), and 86.5% of participants showed a significant association. Because global signal regression forces the mean inter-regional correlation towards zero, it injects widespread negative correlations whose magnitude is set by the removed global component; the connectivity profiles of different windows therefore become more similar and variability falls across the whole brain. In line with this, no parcel showed an age-related increase in the global-signal-regressed data, so no Vpos score could be derived from it, and the Vneg of the two pipelines did not align (r = -0.34 with the main Vpos and r = 0.10 with the main Vneg; Supplementary Table S4; Supplementary Fig. S3). The data reported in the main text therefore come from the pipeline without global signal regression, and the global-signal-regressed result is reported as a boundary condition of the metric.

#### 2.3. Specification checks

The age map was stable across model specifications. When participants were split randomly into two halves, the two independently estimated t maps correlated at r = 0.984, and the Vpos and Vneg masks overlapped with Jaccard indices of 0.93 and 0.77. Adding age at completion of full-time education and the Townsend deprivation index left the map essentially unchanged (r = 0.995; Jaccard 0.91 for Vpos and 0.78 for Vneg), although this model was fitted on the 18,869 participants with education data. Adjusting the linear age effect for curvature gave r = 0.9999 with the reported map. The quadratic term itself reached Bonferroni significance in 17 of 360 parcels, indicating a predominantly linear age gradient with modest regional curvature. (Supplementary Table S4; Supplementary Fig. S4).

### 3. Supplementary Figures

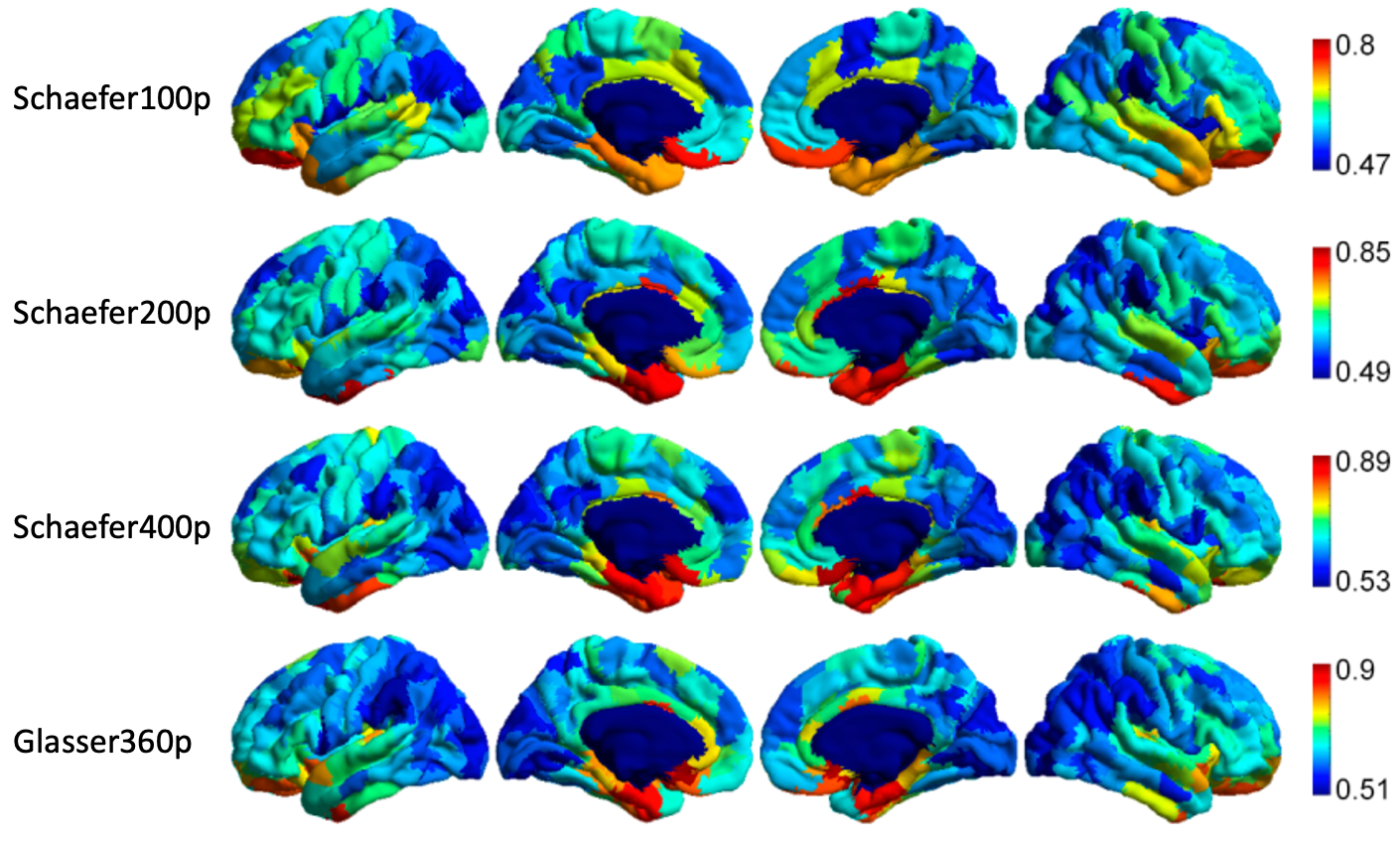

**Figure S1 | Group-averaged cortical functional connectivity variability across four cortical parcellations.** Cortical surface maps of group-averaged regional functional connectivity variability across the UK Biobank resting-state fMRI cohort rendered on four parcellations: Schaefer 100 (top row, range 0.47–0.80), Schaefer 200 (second row, 0.49–0.85), Schaefer 400 (third row, 0.53–0.89), and the primary Glasser 360 parcellation (bottom row, 0.51–0.90; left-to-right: left lateral, left medial, right medial, and right lateral views; Supplementary Table S4).

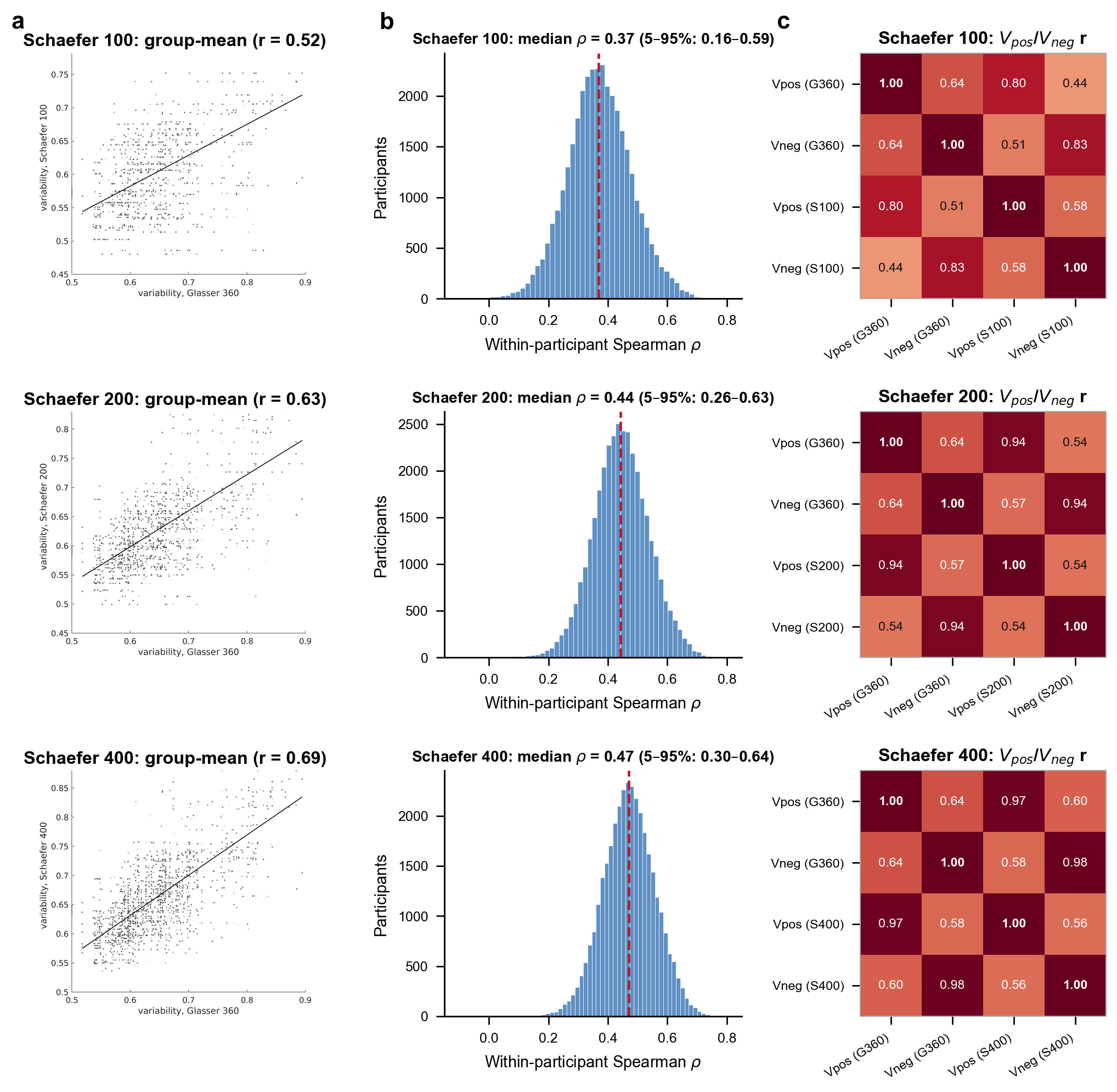

**Figure S2 | Parcellation robustness of the functional connectivity variability map (Glasser 360 vs. Schaefer 100, 200, and 400).** Each row compares the primary Glasser 360 parcellation against one Schaefer resolution (100, 200, and 400 parcels, top to bottom; Supplementary Table S4). a, Vertex-level group-mean variability agreement after projection to fsaverage5 (r = 0.52, 0.63, and 0.69; all P_spin < 0.001). b, Distribution of within-participant Spearman correlations (rho) across n = 36,790–36,860 participants (dashed red line, median rho = 0.37, 0.44, and 0.47). c, Cross-parcellation 4 × 4 Pearson correlation matrices among composite Vpos and Vneg scores (reaching r = 0.97–0.98 between Glasser 360 and Schaefer 400).

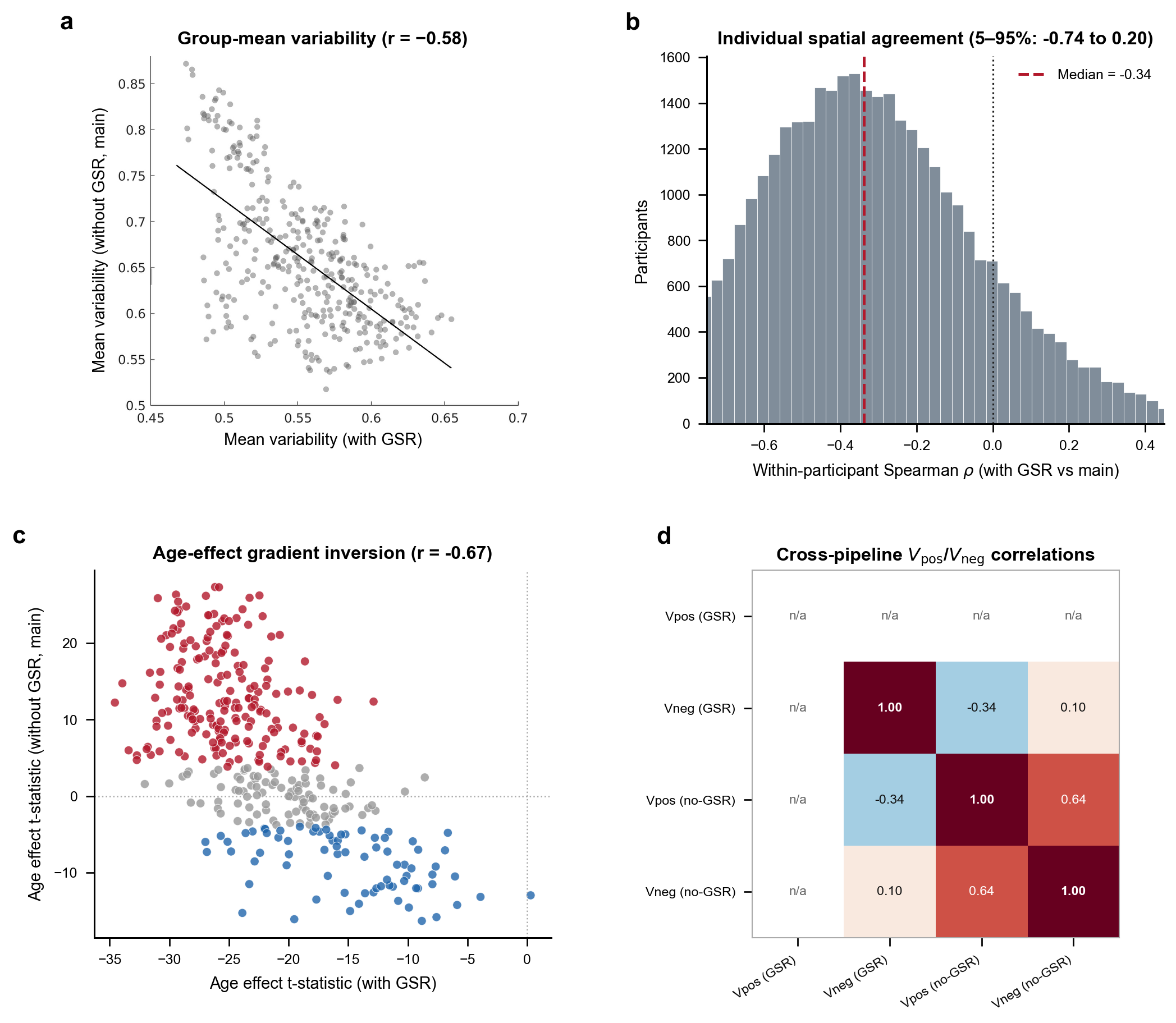

**Figure S3 | Global signal regression (GSR) as a substantive boundary condition.** Comparison of regional connectivity variability pipelines computed with GSR versus without GSR (main pipeline; Supplementary Table S4). a, Group-mean regional variability with GSR (x-axis) versus without GSR (main, y-axis; r = −0.58). b, Distribution of within-participant Spearman correlations between with-GSR and main no-GSR spatial maps (median rho = −0.34, 5th–95th percentile −0.74 to +0.20). c, Parcel-wise age-effect t-statistics across all 360 Glasser regions with GSR (x-axis) versus without GSR (main, y-axis; r = −0.67; red, main Vpos; blue, main Vneg), showing gradient inversion under GSR. d, Cross-pipeline 4 × 4 correlation matrix of Vpos and Vneg composite scores (no positive age-increasing parcels survive Bonferroni correction when GSR is applied).

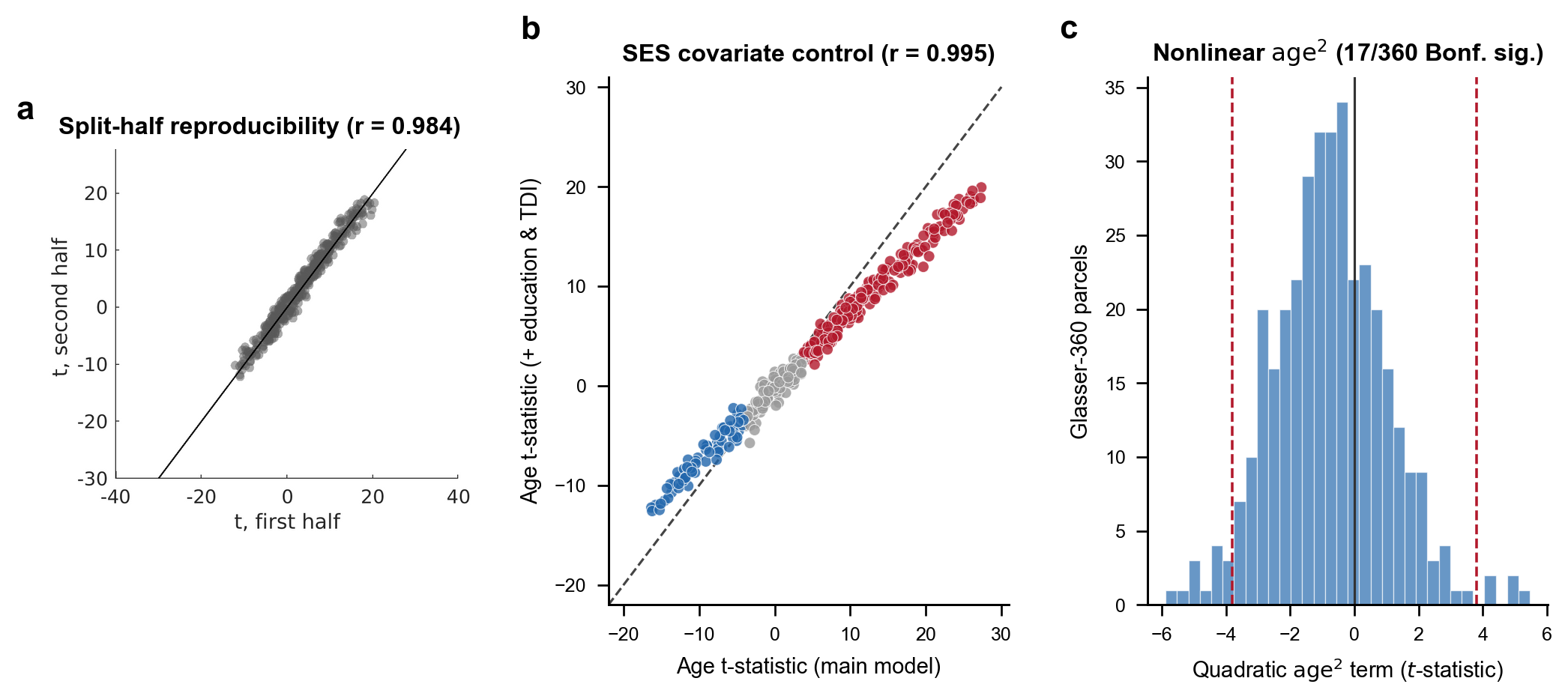

**Figure S4 | Specification and reproducibility checks of the 360-region cortical age map.** a, Split-half reproducibility of regional age t-statistics estimated independently in two random halves of the cohort (r = 0.984; Supplementary Table S4). b, Consistency of regional age t-statistics after additionally adjusting for educational attainment and Townsend Deprivation Index (r = 0.995; red, Vpos; blue, Vneg). c, Distribution of quadratic age (age^2^) t-statistics across all 360 Glasser parcels (dashed red lines, Bonferroni threshold |t| = 3.81; 17/360 parcels significant).

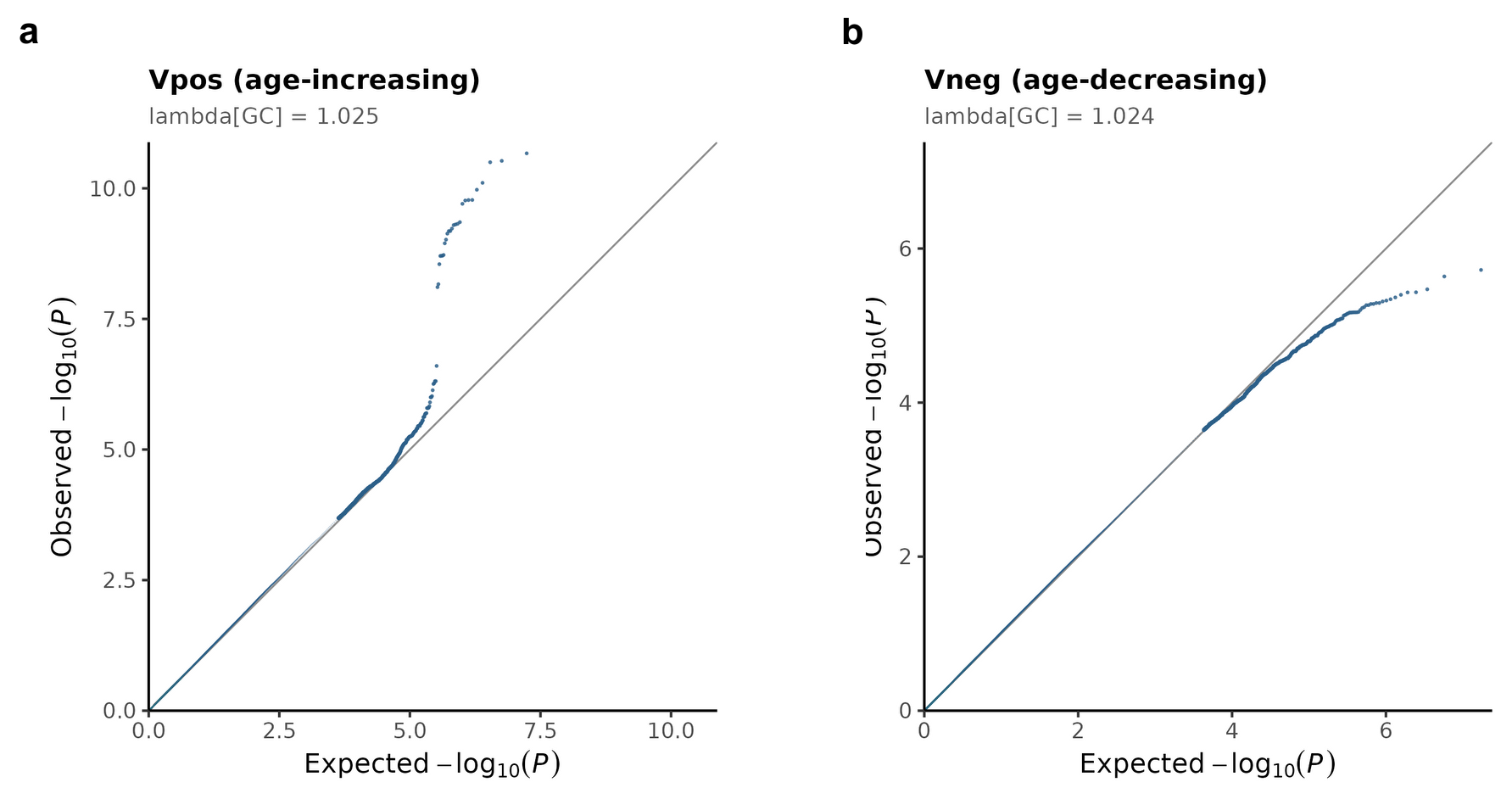

**Figure S5 | Genome-wide association quantile–quantile (QQ) plots for Vpos and Vneg.** Observed versus expected −log10(P) values across 8,605,439 autosomal variants in n = 19,130 British-ancestry UK Biobank participants (accompanying Main Fig. 5a,b and Supplementary Table S8) for Vpos (a, genomic inflation factor lambda_GC = 1.025) and Vneg (b, lambda_GC = 1.024). Minimal deviation from the null diagonal confirms well-controlled population stratification.

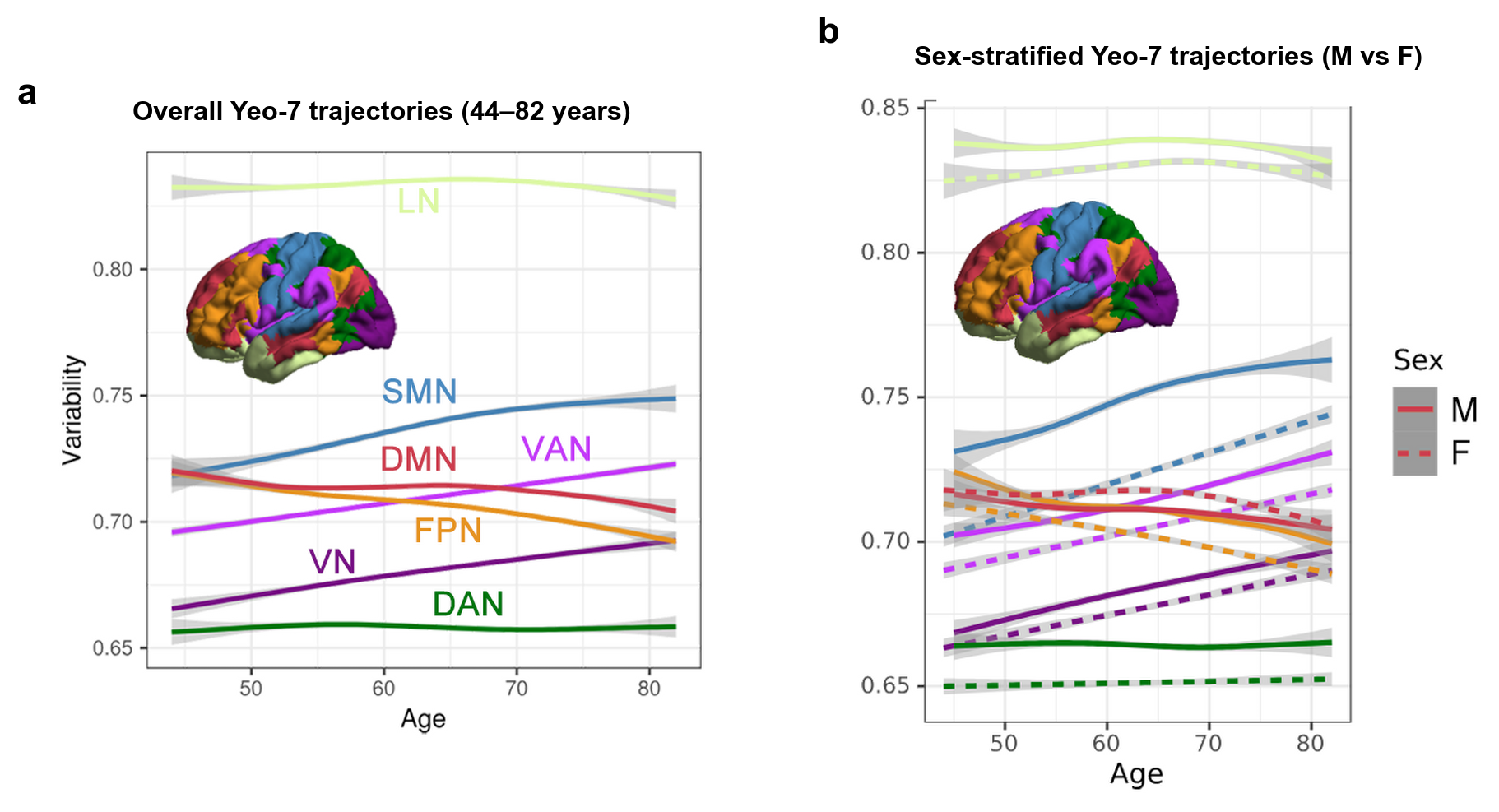

**Figure S6 | Yeo-7 functional network age trajectories across mid-to-late adulthood (44–82 years).** a, Smooth age trajectories of mean functional connectivity variability across the seven Yeo functional networks (SMN, somatomotor; VN, visual; VAN, ventral attention; DAN, dorsal attention; LN, limbic; FPN, frontoparietal; DMN, default mode; shaded bands denote 95% confidence intervals). b, Sex-stratified age trajectories comparing male (solid lines) and female (dashed lines) participants across all seven Yeo networks.

### 4. Supplementary Tables (Table Legends)

**Table S1. Study cohort demographics.** Baseline and imaging-visit demographic characteristics of the UK Biobank analytic sample (N = 36,861).

**Table S2. UK Biobank Data-Field identifiers.** All UKB Data-Field IDs used across neuroimaging, phenome-wide, biomarker, genetic, proteomic, and clinical analyses.

**Table S3. Regional age effects across 360 Glasser parcels.** Linear mixed-effects model results (beta, s.e., standardized beta, t, d.f., P, and Bonferroni-adjusted P) for all 360 parcels (193 Vpos, 75 Vneg; Main Fig. 2).

**Table S4. Robustness and sensitivity analyses.** Cross-parcellation agreement (Schaefer 100/200/400 vs. Glasser 360), GSR boundary-condition checks, split-half reproducibility, SES adjustment, and quadratic age summaries (Supplementary Figs. S1–S4).

**Table S5. Neuromaps spatial decoding.** Two-sided Pearson spatial correlations and 10,000-rotation spin-permutation P values across 67 neuromaps cortical annotations (18 spin-significant maps; Main Fig. 2f).

**Table S6. Clean phenome-wide association results (non-imaging, non-assay).** Bonferroni-significant PHESANT associations across 7,888 non-imaging, non-assay UK Biobank outcomes (P < 6.34 × 10^-6^; 237 Vpos, 42 Vneg; Main Fig. 3).

**Table S7. Brain-wide structural and microstructural IDP associations.** Linear mixed-effects associations of Vpos and Vneg across 547 Instance-2 T1-weighted and dMRI/NODDI image-derived phenotypes (404 Vpos, 232 Vneg Bonferroni-significant; Main Fig. 4).

**Table S8. GWAS lead locus and LDSC SNP-heritability.** Genome-wide significant Chr 2q14.1 variants (P < 5 × 10^-8^ for Vpos; lead SNP rs62158168) and LDSC observed-scale SNP-based heritability (h^2^_SNP) for Vpos and Vneg (Main Fig. 5a–c).

**Table S9. Olink plasma proteome-wide associations.** Associations across 1,459 plasma proteins in the UKB-PPP imaging subsample (Bonferroni threshold P < 3.43 × 10^-5^; PROK1 for Vpos; Main Fig. 5d).

**Table S10. Targeted blood and metabolic biomarker associations.** Linear mixed-effects associations across 136 numeric Category 717 blood and urine biomarkers (272 marker–score tests; within-family Bonferroni FWE P < 1.84 × 10^-4^ yielding 8 FWE-significant hits, plus secondary FDR q < 0.05; Main Fig. 6).

**Table S11. Exploratory lifestyle mediation models.** Bootstrap mediation results (5,000 resamples; indirect, direct, and total effects with 95% CIs) at Instance 2 (cross-sectional) and Instance 3 (prospective; Main Fig. 7a).

**Table S12. Prospective Cox proportional hazards survival models.** Hazard ratios per s.d. of Vpos and Vneg across 75 incident ICD-10 diagnoses (≥100 incident events; median follow-up 4.34 years; Main Fig. 7b).

All Supplementary Tables (Tables S1–S12) are provided in the accompanying Excel workbook (Supplementary_Tables_Submission.xlsx).
